# Characterizing Major Centromere Clusters across Human Populations

**DOI:** 10.64898/2026.12.03.771236

**Authors:** Songbo Wang, Songyang Li, Weishun Zeng, Yuhang Cui, Yu Chai, Shaokang Shi, Yang Gao, Ziyi Yang, Baonan Wang, Chunchun Yuan, Yu Lu, Cheng Quan, Zhaoqing Yang, Yifei Gao, Xia Tang, Qi Liu, Zhuoyang Shen, Lian Deng, Xiaoming Zhang, Yongjun Wang, Huijun Yuan, Gangqiao Zhou, Yan Lu, Jiayou Chu, Li Jin, Chinese Pangenome Consortium (CPC), Shuhua Xu, Kai Ye

## Abstract

Human centromeres exhibit extensive sequence and structural diversity, yet their recurrent architectures and evolutionary relationships remain poorly understood at the population level. Here, we analyzed 23,540 complete centromere sequences from 1,542 haplotype genomes in CPC2, HPRC2 and HGSVC3. We developed Principal HOR Analysis (PHA), a framework based on recurrent higher-order repeat (HOR), to identify major centromere clusters representing recurrent centromere architectures across human populations. PHA identified 60 distinct centromere clusters across the genome, revealing substantial chromosome-specific and population-associated differences in centromere architectures, including HOR composition, frequency profiles and genomic arrangements. These differences were reflected in three major patterns of centromere differentiation: the emergence of HOR variants, shifts in HOR frequencies and large-scale duplication of existing HOR arrays, respectively. Beyond centromere architectures, these clusters exhibited distinct epigenetic landscapes, reflected in cluster-specific distributions in centromere dip region (CDR) lengths and positions. Phylogenetic analyses of flanking monomeric sequences further revealed a strong concordance between sequence divergence and PHA-defined centromere clusters, suggesting potential evolutionary relationships among centromeres, particularly between chromosomes sharing homologous HOR arrays, such as chromosomes 13/21 and chromosomes 1/5/19. Together, by shifting the focus from extensive centromere variations to major centromere clusters, this study establishes a population-scale framework for characterizing recurrent centromere architectures and provide new insights into their epigenetic features and evolutionary history.

## Introduction

Centromeres are essential chromosomal regions that serve as assembly sites for kinetochores, ensuring accurate chromosome segregation during cell division^1,2^. Despite their fundamental role in maintaining genomic stability^3-5^, their highly repetitive sequences and near-identical structures have historically hindered comprehensive characterization^6-8^. Recent advances in long-read sequencing^9,10^ and genome assembly^11,12^ have revolutionized centromere research, enabling the generation of complete centromeric sequences and systematic investigations of their genetic and epigenetic landscapes. Studies spanning individual chromosomes (e.g. chromosome 8^13^ and X^14^), individual genomes (e.g., CHM13^15,16^ and T2T-CQ^17^) and population-scale projects (e.g., HGSVC^18,19^ and HPRC^20,21^) have substantially advanced our understanding of the diversities of centromere sequence, variation, and evolution.

However, previous studies have largely focused on seemingly boundless centromere variants^16,19,22^, with relatively limited attention given to the recurrent centromere architectures at the population level. This bias partly reflects the extensive efforts to characterize sequence variation at both the α-satellite (αSat) monomer^23^ and higher-order repeat (HOR)^24,25^ array levels. Given the rapid evolution of centromeres^9,26,27^, such analyses inevitably uncover numerous rare and sample-specific patterns, making it challenging to distinguish recurrent architectures from individual-specific variations. Moreover, cross-sample centromere comparisons have primarily relied on sequence alignment^22,28,29^, which is susceptible to alignment artifacts in highly repetitive centromeric regions and becomes computationally demanding at the population scale. An alternative approach is to identify centromere haplotypes based on divergence-time thresholds applied to phylogenetic trees^19^. However, these trees and thresholds are typically defined for specific datasets and are therefore difficult to generalize across studies. Overall, these limitations highlight the need for a scalable framework to systematically characterize and compare centromeres across population genomes.

To address these limitations, we compiled 23,540 complete centromere sequences from CPC2 (948 haplotypes, all from Chinese individuals), HPRC2^20^ and HGSVC3^18^ (464 and 130 haplotypes, respectively, spanning five continental groups). This population-scale dataset enabled us to systematically characterize centromeres across human populations. More importantly, we developed Principal HOR Analysis (PHA), a framework for identifying major centromere clusters representing distinct centromere architectures in large-scale genomic datasets. Using PHA, we identified 60 centromere clusters across the genome, with one to six clusters per chromosome. These clusters exhibited distinct architectures of HOR composition, frequency and arrangement, as well as population-associated distributions. By integrating methylation data, we further identified cluster-specific epigenetic differences and found that previously reported population-level variation in centromeric epigenetic profiles was associated with differences in centromere cluster composition across populations. Finally, we found that variation in flanking monomeric sequences was associated with HOR architectures, providing insights into potential evolutionary relationships among centromere clusters, particularly those on chromosomes sharing homologous HOR arrays. Together, this study provides a population-scale view of human centromeres by shifting the focus from individual centromere variants to major clusters and recurrent architectures, thereby integrating their sequence diversities, epigenetic profiles, population distributions and potential evolutionary relationships.

## Results

### Overview of the 23,540 centromeres

Leveraging recently published human genome projects **(Fig. 1a)**, including CPC2 (948 haplotypes), HPRC2^20^ (464 haplotypes) and HGSVC3^18^ (130 haplotypes), we compiled a comprehensive dataset comprising 1,542 haplotype genomes and 23,540 complete centromere sequences from chromosome 1 to chromosome Y (**Supplementary Table 1**). Specifically, 14,322 (61%) of these centromere sequences were derived from the CHN population, where the CPC2 project contributed the majority (n=13,404), accounting for 94% of all CHN centromeres and 57% of the entire dataset. The remaining 9,218 (39%) centromere sequences originated from non-CHN populations spanning five continental groups (**Supplementary Table 2**), including AFR (n=3,444, 15%), EUR (n=1,351, 6%), AMR (n=1,796, 7%), SAS (n=1,495, 6%) and non-CHN EAS (n=1,132, 5%). The number of complete centromeres varied across chromosomes **(Fig. 1b)**, ranging from 307 on chromosome Y to 1,404 on chromosome 11, with 14 chromosomes (1-2, 5, 7-8, 10-12, 14, 16 and 19-22) harboring more than 1,000 centromere sequences. Collectively, this extensive dataset enables the characterization and comparison of centromeres at the population level, with a particular focus on the CHN population.

**Fig. 1.**
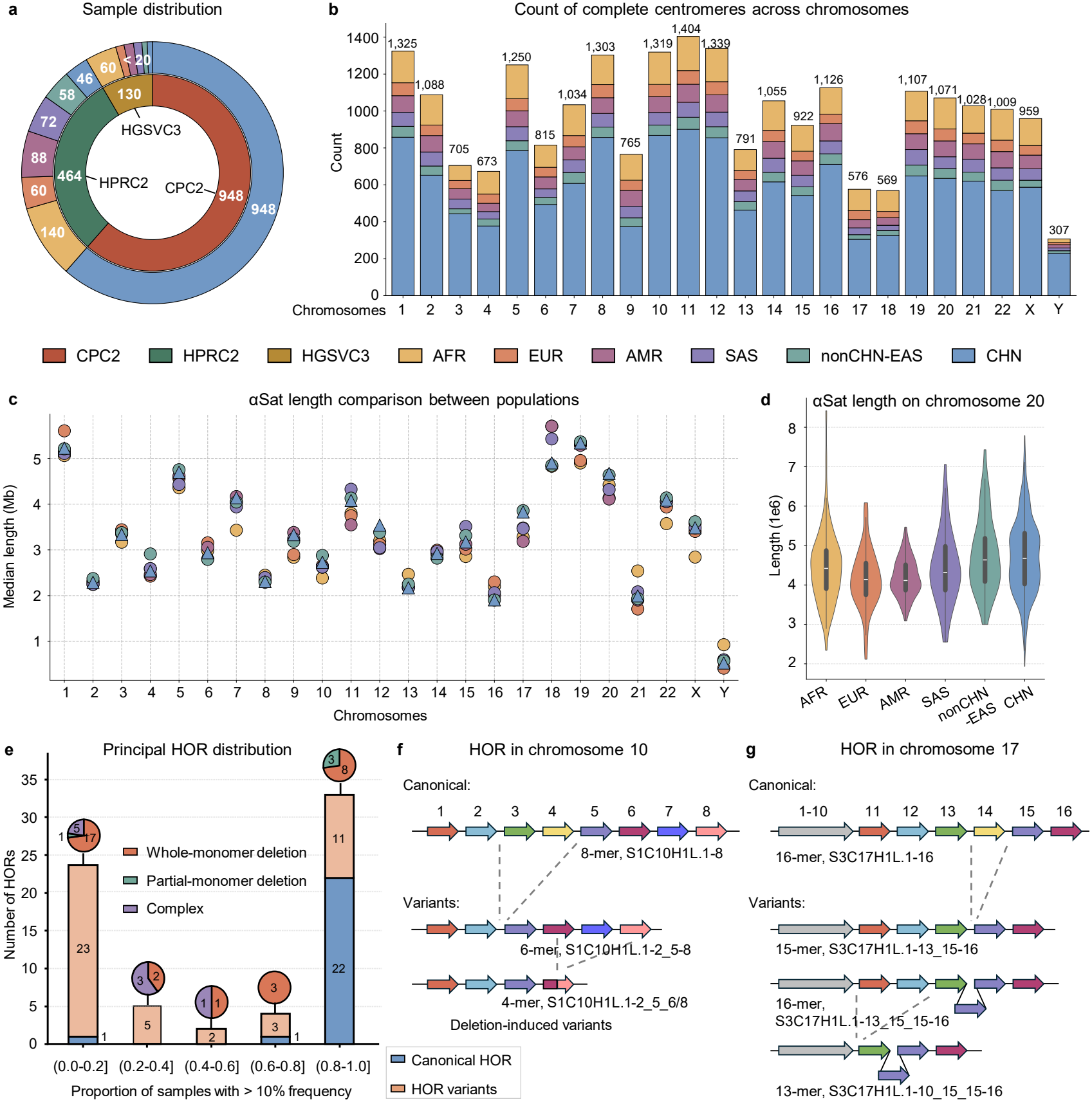
Overview of samples, αSats and HORs. **a,** Number of samples from the three genome projects and six populations. **b,** Number of complete centromere sequences across chromosomes and populations. **c,** αSat length comparison among populations across chromosomes. **d,** αSat length comparison among populations on chromosome 20. **e,** Distribution of principal HORs according to the proportion of samples with >10% frequency. HOR variants were classified into three categories according to their structural differences from the canonical HORs. **f** and **g**, Structural differences among principal HORs on chromosomes 10 and 17, respectively. Boxplots are defined as described in **Methods**.

### Alpha satellites (αSat)

The core functional αSat were annotated using an HMM-based search approach^15,30^ **(Methods** and **Supplementary Table 3)**. We first compared αSat lengths across populations **(Fig. 1c, Supplementary Fig. 1** and **Supplementary Table 4**) and identified significant cross-population differences on 17 chromosomes (chromosomes 5, 7, 9-13 and 15-Y; Kruskal-Wallis test, P < 0.05). Among these chromosomes, CHN samples tended to exhibit longer (ranking top two) αSat arrays on chromosomes 5, 7, 9, 10, 12, 17, 19, 20 and 22, but shorter (ranking last two) arrays on chromosomes 13, 16 and Y (**Fig. 1c**). For example, on chromosome 20, CHN samples exhibited the largest median αSat length (4.67 Mb), significantly exceeding those of other continental populations (4.11-4.42 Mb; Mann-Whitney U test, P < 0.05, **Fig. 1d** and **Supplementary Table 4**). An even larger difference was observed on chromosome 12, where the median αSat length in CHN samples was 3.54 Mb, compared with 3.03-3.20 Mb in other continental populations. Notably, non-CHN EAS samples exhibited comparable median lengths of 4.64 Mb and 3.38 Mb on chromosomes 20 and 12, respectively, suggesting greater similarity in αSat length between East Asian populations than between continental groups (**Fig. 1c** and **Supplementary Table 4**). In contrast, AFR samples generally exhibited shorter αSat lengths (**Supplementary Fig. 1**), with the smallest median lengths on 9 (chromosomes 5, 7, 9, 10, 15, 18, 19, 22 and X) out of the 17 chromosomes with cross-population significance, but the largest median lengths on chromosomes 13, 21 and Y. Collectively, these findings highlighted notable chromosome-specific and population-specific variations in αSat length.

### High Order Repeats (HORs) of αSats

αSat sequences are composed of basic units termed monomers, which are arranged into larger repeat units known as higher-order repeats (HORs) and arranged in tandem arrays spanning thousands of copies within centromeres. HORs exhibit substantial structural diversity through monomer rearrangements, giving rise to hundreds of HOR variants per chromosome^19,22^. However, many of these HOR variants are rare and observed in only a small number of samples with only a few occurrences, limiting their utility for distinguishing populations.

To characterize recurrent and representative centromere architectures, we defined principal HORs as those occurring at a frequency of >10% in at least 10 samples. Using this criterion, we identified 68 principal HORs (**Supplementary Table 5** and **Data Availability**), with 1-6 per chromosome. Specifically, these 68 principal HORs comprised 24 canonical HORs **(Fig. 1e)**, in which all constituent monomers followed the canonical order, generally considered to represent the ancestral HOR architecture^19^. The remaining 44 were HOR variants characterized by deviations from this canonical order. Among these variants **(Fig. 1e)**, 35 were derived through monomer deletions, including whole-monomer (n = 31) or partial-monomer (n = 4) deletions. The remaining nine, found on chromosomes 3, 4, 7, 10, 17 and 18, involved more complex rearrangements combining monomer duplications and deletions **(Fig. 1f-g).** For example, chromosome 10 harbored three principal HORs, including the canonical 8-mer HOR (S1C10H1L.1-8) and two variants **(Fig. 1f)**. Deletion of monomers 3 and 4 generated the 6-mer variant (S1C10H1L.1-2_5-8), while further whole and partial deletions of monomers 6-8 yielded a 4-mer variant (S1C10H1L.1-2_5_6/8).

More complex rearrangements were observed on chromosome 17 **(Fig. 1g)**. An additional copy of monomer 15 was inserted into the deletion-derived 15-mer variant (S3C17H1L.1-13_15-16), generating a 16-mer complex variant (S3C17H1L.1-13_15_15-16) involving both monomer deletion and duplication. Subsequent deletion of monomers 11 and 12 from this variant produced a 13-mer complex variant (S3C17H1L.1-10_15_15-16). Moreover, the three HOR variants exhibited markedly different distributions across samples (**Supplementary Table 5** and **Data Availability**): although the simple 15-mer variant exceeded the 10% frequency threshold in only 62 of 576 samples, it was detected in all 576 samples with frequencies as low as 1.4%. In contrast, the complex 16-mer and 13-mer variants exceeded the 10% threshold in 225 and 229 samples, respectively, but were completely absent from 19 and 343 samples, respectively. Together, these findings revealed contrasting HOR distributions on chromosome 17, where canonical HORs and the simple 15-mer variant were broadly shared across samples, whereas complex variants showed more restricted distributions.

### Principle HOR Analysis (PHA) for centromere clusters

To identify recurrent centromere architectures in population-scale samples, we developed Principal HORs Analysis (PHA, **Fig. 2a and Methods**), a framework based on the frequency profiles of the 68 principal HORs quantified in each sample. For each chromosome, we projected samples onto pairwise PHA plots, with each axis representing the frequency of a principal HOR. Samples with similar HOR frequency profiles were positioned closer together, allowing us to identify distinct sample clusters potentially representing shared centromere architectures. As a result, PHA identified in total 60 distinct centromere clusters **(Fig. 2b)**, with one to six clusters per chromosome **(Supplementary Table 6** and **Supplementary Fig. 2-19)**. Six chromosomes had only one cluster: chromosomes 3, 15, 18 and Y showed no apparent cluster differentiation (**Supplementary Fig. 19)**, whereas chromosomes 14, 22 and X contained only one principal HOR **(Supplementary Table 5)**. Among the remaining 17 chromosomes **(Supplementary Fig. 2-18)**, seven (chromosomes 1, 6, 7, 9, 11, 12 and 16) had two clusters; five (chromosomes 2, 4, 5, 8 and 17) had three; two (chromosomes 10 and 21) had four; and two (chromosomes 13 and 20) had five. Chromosome 19 exhibited the greatest diversity, with six distinct clusters. **(Fig. 2c** and **Supplementary Fig. 16a)**.

**Fig. 2.**
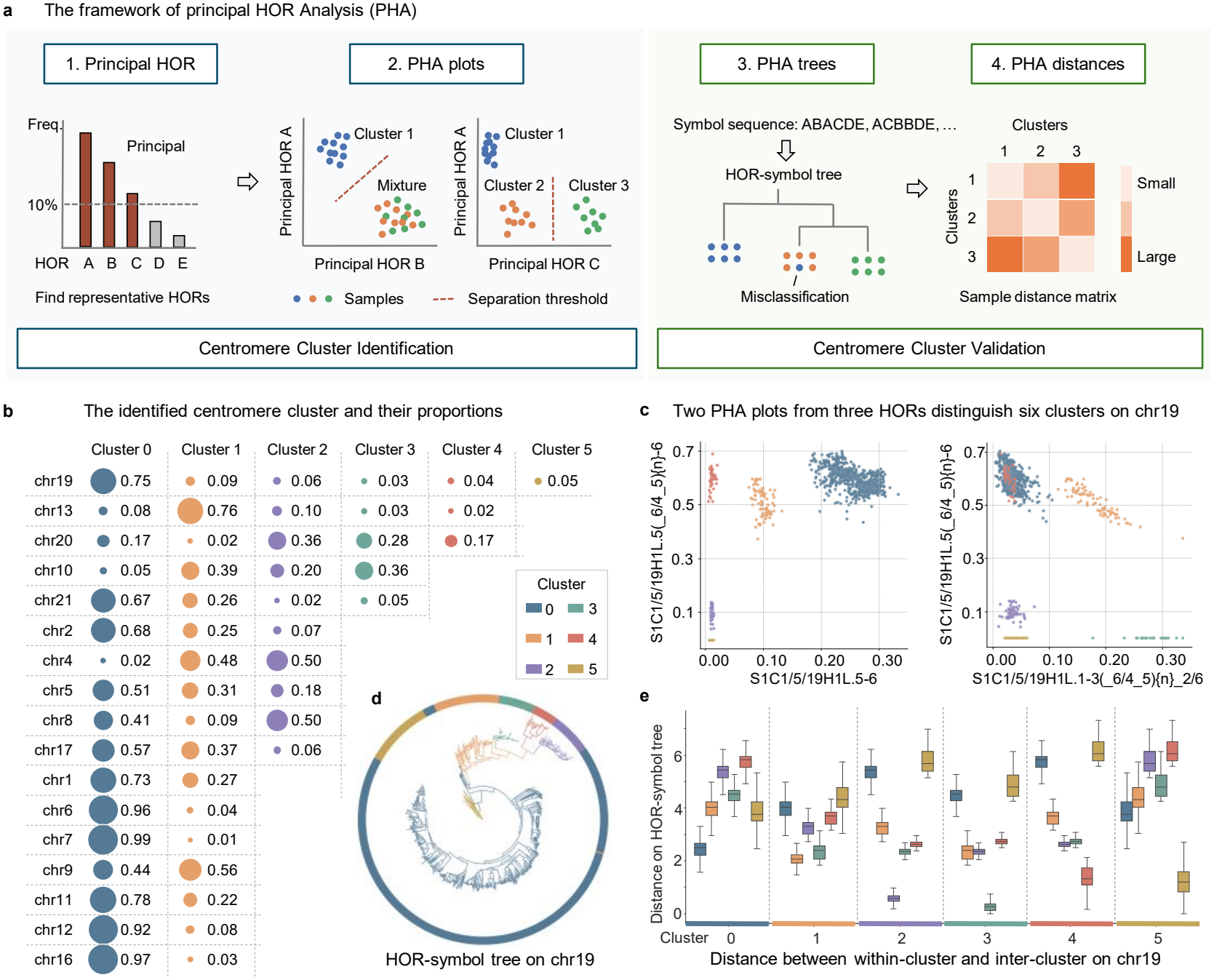
PHA framework for centromere cluster identification. **a,** Schematic overview of the PHA framework. Centromere clusters were identified based on PHA plots of principal HORs and subsequently validated using HOR-symbol trees and the pairwise distances calculated on trees. **b,** Proportions of identified centromere clusters across chromosomes. Chromosomes with only one centromere cluster are not shown. **c,** Chromosome 19, which exhibited the most complex centromere clusters, with six distinct clusters clearly separated in the PHA plots. **d,** HOR-symbol tree of chromosome 19, showing strong concordance with the PHA-plot-defined centromere clusters. **e,** Pairwise distances within and between centromere clusters in the HOR-symbol tree. Intra-cluster distances were significantly lower than inter-cluster distances. Boxplots are defined as described in **Methods**.

Given that PHA clustering relies solely on principal HOR frequencies and does not explicitly account for their genomic arrangements, we further evaluated the identified clusters using HOR-symbol trees **(Fig. 2a** and **Methods)**. In these trees, each centromere was represented as a symbol sequence encoding its HOR array in genomic order. If the identified centromere clusters reflected distinct HOR architectures, samples from the same cluster would be expected to group on the same tree branch **(Fig. 2d)** and exhibit shorter pairwise distances than samples from different clusters **(Fig. 2e)**. We first extracted pairwise distance matrices from the trees and compared intra-cluster distances with the corresponding inter-cluster distances (**Supplementary Table 7**). Consequently, all 69 inter-cluster comparisons showed significantly greater distances than the corresponding intra-cluster distances (Mann-Whitney U test, P < 0.05). In 42 comparisons, inter-cluster distances were more than twice the corresponding intra-cluster distances, with the largest difference reaching 13.6-fold. **(Fig. 3a** and **Supplementary Table 7)**. We also quantified classification discrepancies between centromere clusters and tree-based groupings, defining a misclassification as a sample whose tree placement was inconsistent with its assigned cluster **(Methods)**. The mean misclassification rate was only 0.18%, and 53 of the 69 cluster pairs showed no misclassification **(Fig. 3b** and **Supplementary Table 7)**. Therefore, the resulting symbol trees showed strong support for the identified centromere clusters.

**Fig 3.**
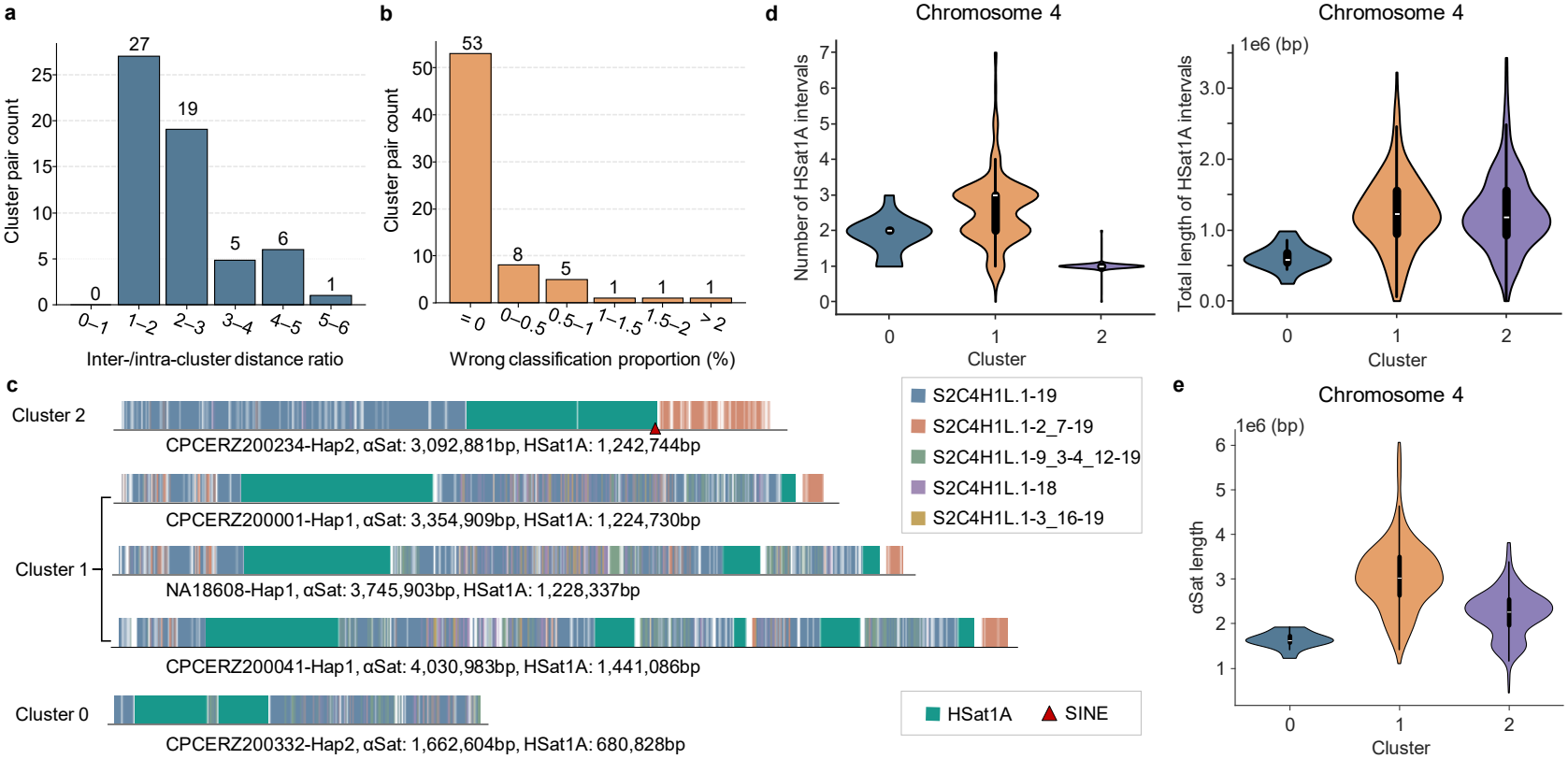
Validation of centromere clusters. **a,** Ratio of inter-cluster to intra-cluster distances on the HOR-symbol trees for each pair of centromere clusters. **b,** Proportion of misclassified samples between centromere clusters defined by PHA plots and HOR-symbol trees. **c,** Distinct HSat1A-associated structural patterns among the three centromere clusters on chromosome 4. Cluster 2 was characterized by a single continuous HSat1A interval, whereas cluster 1 exhibited multiple fragmented intervals and cluster 0 contained shorter HSat1A intervals. **d,** Number of HSat1A intervals (left) and total HSat1A length (right) across the three clusters on chromosome 4. **e,** Comparison of αSat lengths among the three centromere clusters on chromosome 4. Boxplots are defined as described in **Methods**.

Distinct and large-scale centromere rearrangements provide additional evidence supporting the differentiation of centromere clusters. Chromosome 1 served as a representative example, where Mb-level inversions would happen at q-arm-proximal locations^19^. Samples with and without this large inversion, accounting for 27% and 73% of the involved samples, respectively, were completely separated into two centromere clusters **(Supplementary Fig. 2a** and **Supplementary Table 8)**. All samples carrying the inversion grouped on a distinct tree branch **(Supplementary Fig. 2b)**, with no misclassification and a 2.9-fold increase in inter-cluster relative to intra-cluster distance (Supplementary Table 7 and Supplementary Fig. 2c-d).

Chromosome 4, which comprised three clusters, provided another illustrative example **(Supplementary Fig. 4a-c)**. Human Satellite 1A (HSat1A) has previously been reported within chromosome 4 HOR arrays^22,28^, with at least one HSat1A insertion present. We observed distinct HSat1A structures among the three PHA-defined centromere clusters **(Fig. 3c)**. First, we identified that samples in cluster 2 typically contained a SINE insertion and only one whole HSat1A interval, whereas cluster 1 showed a more fragmented pattern: 90% of its samples contained two or more HSat1A intervals, and some had as many as seven **(Fig. 3d** and **Supplementary Table 9)**. Despite the greater number of HSat1A intervals in cluster 1, its total HSat1A length was comparable to that of cluster 2, and both clusters had greater total HSat1A lengths than cluster 0 **(Fig. 3d)**. These patterns raised the possibility that the multiple HSat1A intervals found in cluster 1 arose through HOR expansion within the whole HSat1A region found in cluster 2, resulting in its fragmentation into multiple intervals **(Fig. 3c)**.

Consistent with this interpretation, cluster 1 had a significantly greater αSat length (median 3.02 Mb) than cluster 2 (median 2.26 Mb; Mann-Whitney U test, adjusted P = 4.3e-47; **Fig. 3e** and **Supplementary Table 10**). The structure of cluster 0 may instead reflect large deletions affecting the regions between HSat1A intervals in cluster 1, consistent with its lowest HSat1A (**Fig. 3d**) and αSat lengths (median 1.62 Mb, **Fig. 3e**).

Together, these results demonstrated that PHA identified robust and accurate centromere clusters that correspond to substantial differences in centromeric architectures.

### The arrangements and epigenetic differences of centromere clusters

We next investigated differences in HOR arrangements among centromere clusters and their potential implications for centromere epigenetic landscapes. Across 17 chromosomes with more than one centromere cluster (chromosomes 1-2, 4-13, 16-17, 19-21), we identified two distinct patterns of cluster differentiation in the PHA plots: spatially distinct clusters, characterized by the emergence of HOR variants or abrupt changes in HOR frequencies, and parallel-shift clusters, associated with large-scale duplications of existing HOR arrays. To investigate the potential epigenetic consequences of these centromere clusters, we identified centromere dip regions (CDRs)^31–33^, defined as hypomethylated regions within HOR arrays associated with kinetochore assembly, and compared their lengths and positions across centromere clusters **(Methods** and **Supplementary Table 11-12)**.

#### Spatially distinct clusters associated with HOR variants

In the PHA plots, spatially distinct clusters showed clear separation. On chromosomes 1, 4-7, 10-13, 16, 17, and 19-21, this differentiation was driven by the emergence of HOR variants, marked changes in HOR frequencies, or a combination of both. The first pattern involved the prevalence of specific HOR variants in particular clusters, in contrast to canonical HORs shared across clusters, thereby facilitating cluster differentiation in the PHA plots. The second pattern involved substantial changes in the frequencies of shared HORs among clusters, typically characterized by increases or decreases of particular HORs.

Among the six chromosomes exhibiting two centromere clusters, four (chromosomes 1, 6, 7, and 16, **Supplementary Fig. 2, 6, 7 and 14**, respectively) exhibited cluster-specific HOR variants that provided clear distinctions between clusters. For example, on chromosome 16, an 8-mer HOR variant (S1C16H1L.2-9), generated by deletion of the first and last monomers from the canonical 10-mer HOR (S1C16H1L.1-10), distinguished cluster 2. This variant became the predominant HOR in cluster 2 samples, with frequencies ranging from 0.45 to 0.84 (**Supplementary Fig. 14a and Data Availability**). In the remaining two chromosomes with two clusters (chromosomes 11 and 12), no cluster-specific HOR variants were identified. Instead, cluster differentiation was associated with noticeable increases in the frequencies of shared HOR variants, accompanied by decreases in the frequency of the canonical HOR **(Supplementary Fig. 11a and Supplementary Fig. 12a).**

Among the seven chromosomes contained more than two centromere clusters (chromosomes 4, 5, 10, 13, and 19-21, **Supplementary Fig. 4, 5, 10, 13 and 16-18**, respectively), cluster differentiation involved both the emergence of HOR variants and marked changes in their frequencies. Chromosome 10 provided a representative example. Whereas cluster 0 was predominantly composed of the canonical 8-mer HOR (S1C10H1L.1-8), clusters 1-3 exhibited the emergence of the 6-mer (S1C10H1L.1-2_5-8) and 4-mer (S1C10H1L.1-2_5_6/8) HOR variants **(Fig. 1f** and **Supplementary Fig. 10a)**. The latter three clusters were further distinguished by progressive decreases in the frequency of the canonical 8-mer HOR and corresponding increases of the two variants **(Fig. 4a)**. To characterize the arrangements of these variants within HOR arrays, we examined their proportions along the array windows (**Methods**) and found that, the 6-mer variant was preferentially enriched in the middle regions of the arrays, where its proportion was notably higher than at either the p-arm-proximal or q-arm-proximal ends **(Fig. 4b)**. Moreover, its median frequency in these middle regions increased from 0.45-0.55 in cluster 1 to 0.49-0.81 in cluster 2, reaching 0.65-0.98 in cluster 3, where it nearly replaced the canonical HOR **(Supplementary Table 13)**. In contrast, the 4-mer variant showed an opposing spatial pattern, appearing at the array ends and extending towards the middle **(Fig. 4b)**. We next investigated whether these differences in HOR arrangements were accompanied by changes in CDR characteristics. The progressive decrease in the frequency of the canonical 8-mer HOR from cluster 0 to clusters 1-3 coincided with a significant reduction in median HOR array length from 3.0 Mb to 2.6 Mb (Mann-Whitney U test, P < 0.05; **Supplementary Fig. 1 and Supplementary Table 10)**, potentially contributing to the decrease in median CDR length from 195 kb to 165 kb (Mann-Whitney U test, P < 0.05; **Fig. 4c and Supplementary Table 11**). CDR positions also differed significantly among centromere clusters (Kruskal-Wallis test, P = 1.1e-25; **Fig. 4d and Supplementary Table 12**), with CDRs in cluster 0 were predominantly located near the p-arm-proximal end of the HOR array, whereas those in clusters 1-3 were shifted towards the q-arm-proximal end. To quantify these positional differences, we normalized CDR positions within each HOR array by expressing the distance from the array start as a percentage of the total array length. The mean normalized CDR positions were 12%, 19%, 73% and 64% for clusters 0-3, respectively (**Supplementary Table 12**), revealing distinct positional distributions among the four clusters. Although multimodal CDR positioning has been reported previously^19^, its underlying determinants have remained unclear. Our results associated this with distinct centromere clusters on chromosome 10.

**Fig. 4.**
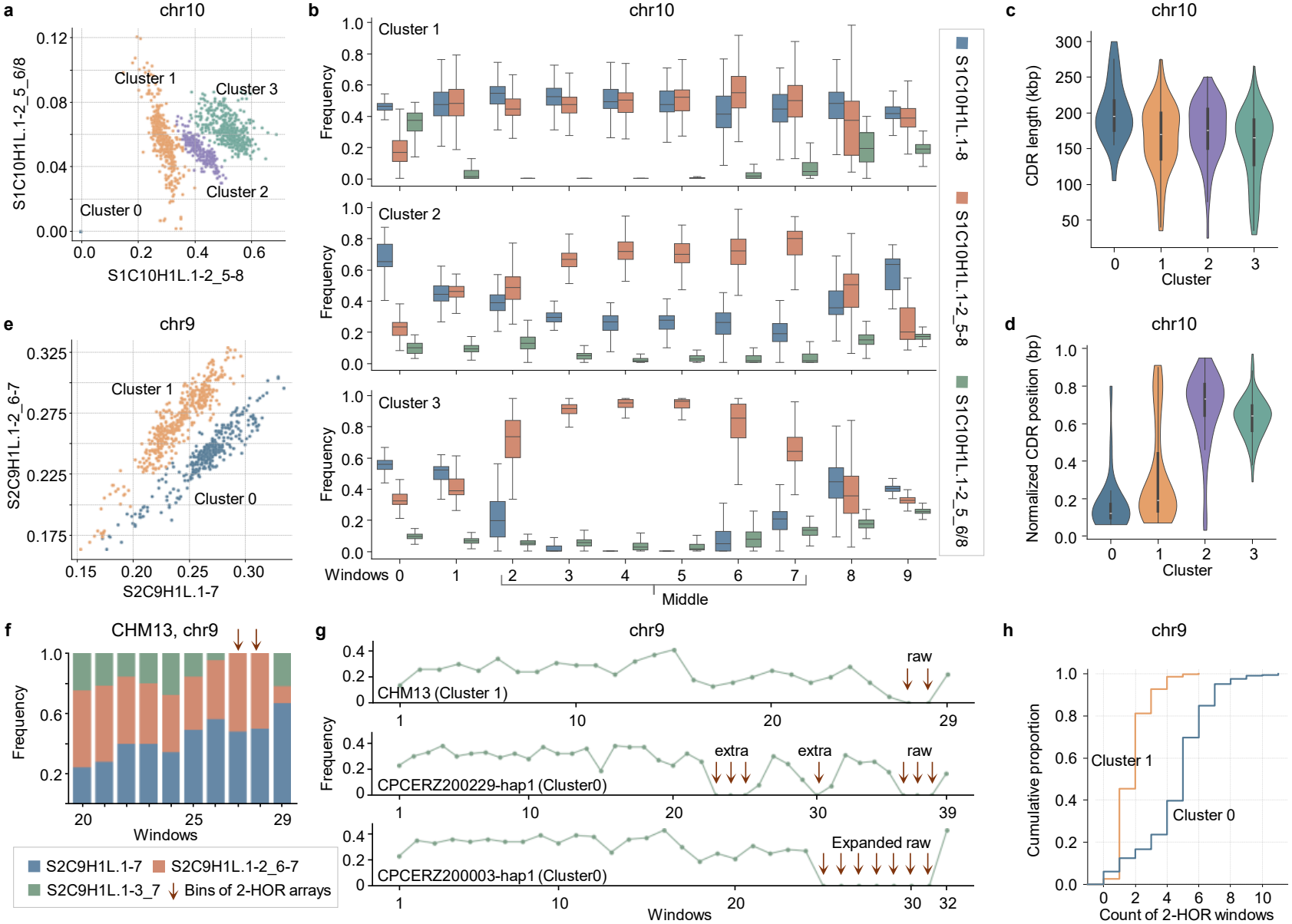
Distinct HOR arrangements and epigenetic alterations of centromere clusters. **a,** PHA plot distinguishing the four centromere clusters on chromosome 10. Cluster 0 lacked both HOR variants, whereas clusters 1-3 exhibited progressively increasing frequencies of the S1C10H1L.1-2_5-8 variant. **b,** Distribution of the three principal HORs along chromosome 10. For each sample, its HOR array was divided into 10 windows. For each cluster, the window results were merged as boxplots across samples belong to this cluster. **c and d,** Comparison of CDR lengths and normalized positions, respectively, among the four centromere clusters on chromosome 10. **e,** PHA plot distinguishing the two centromere clusters on chromosome 9. **f,** Illustration of the 2-HOR and 3-HOR arrays on chromosome 9. The CHM13 HOR array was divided into consecutive, non-overlapping windows of 100 HORs each. The two windows at the end side, noted by red arrows, were identified as containing the 2-HOR array, while the other windows were identified as containing the 3-HOR array. **g,** Two duplication patterns of the 2-HOR array on chromosome 9. The upper panel illustrates the non-duplicated 2-HOR array in cluster 1. The middle panel showed co-duplication of the 2-HOR and 3-HOR arrays, as observed in cluster 0, whereas the bottom panel illustrates tandem self-duplication of the 2-HOR array, also observed in cluster 0. **h,** Cumulative proportions of 2-HOR array window numbers in clusters 0 and 1. Boxplots are defined as described in **Methods**.

The 3-cluster chromosome 4-5, 4-cluster chromosome 21, 5-cluster chromosome 13 and 6-cluster chromosome 19 exhibited patterns similar to chromosome 10, where clusters characterized by the emergence of HOR variants and their frequency changes were accompanied by distinct differences in CDR characteristics **(Supplementary Table 11-12;** the **f** and **g** panels of **Supplementary Fig. 4, 5, 13, 16 and 18)**.

#### Parallel-shift cluster associated with large HOR array duplications

On chromosomes 2, 8 and 9 (**Supplementary Fig. 3, 8, 9**, respectively), we observed systematic shifts between centromere clusters in the PHA plots, reflecting the expansion of particular HOR arrays without the emergence of new HOR variants. Chromosome 9, which contained two centromere clusters, provided a representative example. The two clusters exhibited a systematic displacement in the PHA plot, with cluster 0 showing a higher frequency of the canonical 7-mer HOR (S2C9H1L.1-7) than cluster 1 **(Fig. 4e)**. Further analyses linked this shift to large-scale duplications of specific HOR arrays **(Fig. 4f-h and Supplementary Table 14)**. Specifically, the HOR array in the reference genome CHM13, which was assigned to cluster 1, exhibited two distinct HOR arrays. In 27 of the 29 genome windows (**Methods**), the array comprised a mixture of three HOR types (3-HOR arrays, **Fig. 4f** and the upper panel of **Fig. 4g**): the canonical 7-mer HOR and two 4-mer variants (S2C9H1L.1-2_6-7 and S2C9H1L.1-3_7). In contrast, the two distal windows at the q-arm-proximal end (window 27 and 28) lacked the S2C9H1L.1-3_7 variant and therefore contained only two HOR types (2-HOR arrays, pointed by red arrows in **Fig. 4f)**. In samples belonging to cluster 0, these 2-HOR arrays were expanded through two types of duplication events: co-duplication with adjacent 3-HOR arrays (the middle panel of **Fig.4g**) or tandem self-duplication (the bottom panel of **Fig.4g**). Consequently, 2-HOR arrays were substantially expanded in cluster 0 **(Fig. 4h)**, with an average of 4.8 2-HOR array bins per sample, compared with 2.0 in cluster 1 **(Supplementary Table 14)**.

### Population-associated diversification of centromere clusters

Among the 17 chromosomes with more than one centromere clusters (53 clusters in total), we observed extensive population-associated differences in centromere cluster distributions **(Fig. 5 and Supplementary Table 15)**. First, across the five continental groups (AFR, EUR, AMR, SAS and EAS from HPRC2 and HGSVC3), 45 of the 53 centromere clusters showed significant associations with at least one population (Fisher’s exact test, FDR < 0.05; **Supplementary Table 16**). AFR exhibited the largest number of significant associations, with 19 enriched and 19 depleted cluster-population associations **(Fig. 5a)**, followed by EAS (12 enriched and 10 depleted), AMR (11 and 9), EUR (10 and 5) and SAS (9 and 5). We further identified 29 clusters exhibiting population-restricted enrichment **(Supplementary Table 17)**, defined as being significantly enriched in only one population while being depleted or not significantly different in all other populations. These comprised 16 clusters in AFR, 5 in SAS, 3 each in EUR and EAS, and 2 in AMR. Conversely, 21 clusters showed population-restricted depletion **(Supplementary Table 17)**, being significantly depleted in only one population while being enriched or not significantly different in the remaining populations. Of these, 15 were associated with AFR, 3 with AMR, 2 with EAS and 1 with SAS.

**Fig. 5.**
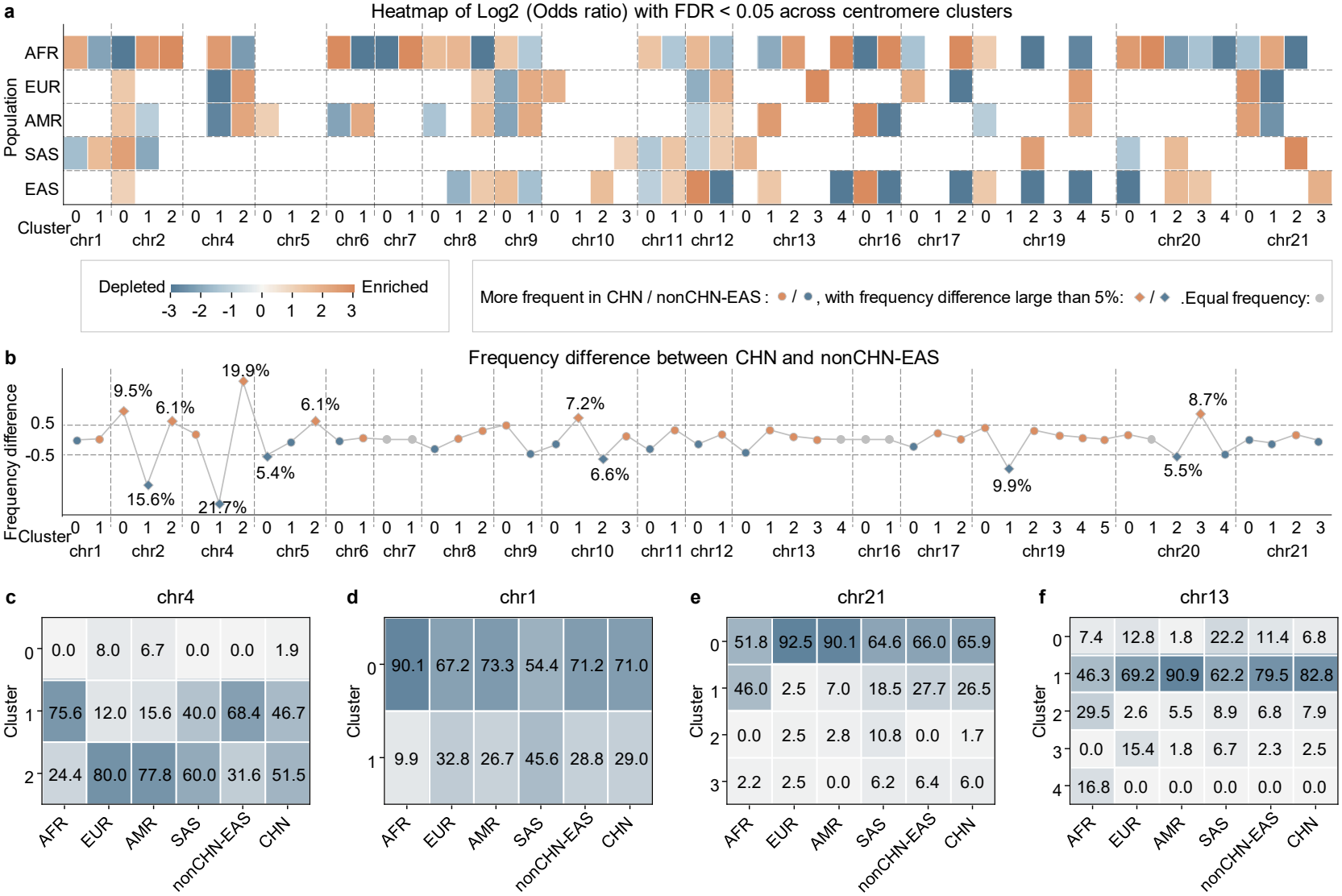
Population distributions of centromere clusters. **a,** Heatmap of log2 odds ratios for centromere clusters across populations. Only significant cluster-population associations (FDR < 0.05) were shown; non-significant associations were indicated in white. Orange indicated cluster enrichment in a population, whereas blue indicated depletion. **b,** Differences in cluster frequencies between the CHN and non-CHN-EAS populations, calculated as the frequency in CHN minus that in non-CHN-EAS. Orange indicated higher frequencies in CHN, whereas blue indicated higher frequencies in non-CHN-EAS and gray indicated equal frequencies. Frequency differences exceeding 5% were marked with diamonds and annotated with their exact values. **c-f,** the cluster distribution (%) across populations of chromosome 4, 1, 21, and 13, respectively.

Next, we compared centromere cluster distributions between CHN and non-CHN EAS (**Fig. 5b**, samples from all three projects), the latter comprising Japanese (JPT) and Vietnamese (KHV) samples. Despite their shared classification within the broader EAS group^34,35^, 12 centromere clusters differed in frequency by more than 5% between CHN and non-CHN EAS. These differences were particularly evident on complex chromosomes containing more than two clusters, including chromosomes 2, 4, 5, 10, 19 and 20 (**Fig. 5b**).

At the chromosome level, we identified two major patterns of population-associated cluster differentiation. The first, which we termed the predominant-cluster shift, was observed on chromosomes 2, 4, 8-10, 17 and 20 (the **f** panels of **Supplementary Fig. 3, 4, 8-10, 15 and 17**, respectively), where the most prevalent cluster differed among populations. Chromosome 4 provides a representative example (**Fig. 5c** and **Supplementary Fig. 4f**). Cluster 1 was predominant in AFR and non-CHN EAS, whereas cluster 2 was predominant in EUR, AMR, SAS and CHN. Specifically, cluster 2, characterized by a single continuous HSat1A segment (**Fig. 3c**), was significantly depleted in AFR (24.4%; FDR = 2.02e-9, **Supplementary Table 16**) but enriched in EUR (80.0%; FDR = 4.78e-6) and AMR (77.8%; FDR = 8.14e-5). In contrast, cluster 1, characterized by multiple HSat1A fragments (**Fig. 3c**), predominated in AFR (75.6%), with substantially lower frequencies in EUR (12.0%) and AMR (15.6%), and an intermediate frequency in SAS (40.0%). Non-CHN EAS also showed a relatively high frequency of cluster 1 (68.4%). Cluster 0, characterized by shorter HSat1A segments (**Fig. 3d**), only occurred at relatively low frequencies in CNH (1.9%), AMR (6.7%) and EUR (8.0%). Notably, the relative frequencies of clusters 1 and 2 differed between CHN and non-CHN EAS (**Fig. 5c**): non-CHN EAS showed a higher proportion of cluster 1 than cluster 2 (68.4% versus 31.6%), whereas CHN exhibited the opposite (46.7% versus 51.5%). These results highlighted substantial population-associated shifts in the distribution of distinct HSat1A-associated centromere clusters on chromosome 4.

The second pattern, which we termed the predominant-cluster fade, was observed on chromosomes 1, 6, 11-13, 16 and 21 (the **f** panels of **Supplementary Fig. 2, 6, 11-13, 14 and 18**, respectively). In these cases, the same cluster remained the most prevalent across populations, but its frequency decreased in certain populations, accompanied by an increased contribution from alternative clusters. Chromosome 1, where cluster 1 harbors large-scale inversions relative to cluster 0, provided a representative example (**Fig. 5d**). Cluster 1 was significantly depleted in AFR (9.9%; FDR = 9.34e-8), compared with frequencies of 26.7-45.6% in the other populations. Accordingly, although cluster 0 remained the predominant architecture in all populations, its frequency was substantially higher in AFR (90.1%) than in the other populations (54.4-73.3%). This distribution indicated a lower prevalence of the large-scale inversion-associated centromeres in AFR.

Population-associated differences were particularly pronounced on chromosomes with more complex centromere architectures. On chromosome 21 (**Fig. 5e** and **Supplementary Table 15**), which contained four clusters, AMR and EUR were strongly dominated by cluster 0, with frequencies of 92.5% and 90.1%, respectively. In AFR, clusters 0 and 1 occurred at comparable frequencies (51.8% and 46.0%, respectively). Clusters 2 and 3 were rare in these three populations, with frequencies ranging from 0% to 2.8%. By comparison, SAS showed the highest frequency of cluster 2 (10.8%), whereas nonCHN-EAS showed the highest frequency of cluster 3 (6.4%). Chromosome 13 exhibited even greater population-associated architectural diversity (**Fig. 5f** and **Supplementary Table 15-16**), with five clusters displaying distinct frequency distributions. Cluster 0 was significantly enriched in SAS (22.2%; FDR = 0.0154). Cluster 1, the predominant cluster across all populations, was significantly depleted in AFR (46.3%; FDR = 1.45e-6) but enriched in AMR (90.9%; FDR = 1.58e-4). Cluster 2 was significantly enriched in AFR (29.5%), despite its relatively low frequencies in the other populations (2.6-8.9%). Cluster 3 was enriched in EUR (15.4%) but remained relatively rare, ranging from 0% (AFR) to 6.7 (SAS). Finally, cluster 4 showed a particularly restricted distribution, being detected exclusively in AFR (16.8%).

Together, these findings reveal pronounced population-associated differences in centromere cluster distributions, highlighting the substantial diversity observed in AFR and the distribution differences of CHN relative to other EAS populations.

### Monomeric divergence and evolutionary relationships of centromere clusters

Having identified distinct architectures and epigenetic landscapes among centromere clusters, we next investigated their evolutionary relationships. We included the chimpanzee genome as an outgroup and used an estimated human-chimpanzee divergence time of 6.2 million years ago (Ma)^36^. Following established approaches to centromere phylogenetic analysis^19,22^, we used flanking monomeric sequences, which are presumed to be in linkage disequilibrium with the HOR regions, for evolutionary inference (**Methods**). Specifically, we extracted 20kb sequences from the monomeric regions immediately flanking the HOR arrays in both human and chimpanzee genomes, identified based on alignment to the CHM13 reference genome. We then constructed maximum-likelihood phylogenetic trees (**Methods**) for the 17 chromosomes containing more than two centromere clusters (53 clusters in total).

#### Concordance between monomeric divergence and centromere clusters

To assess whether flanking monomeric sequences captured sequence differences associated with core HOR regions, we first quantified flanking sequence similarity between the flanking monomeric regions of each sample and the corresponding regions in the CHM13 reference genome, using the proportion of matched bases (**Methods**). Across the 17 chromosomes with more than two clusters, flanking monomeric sequence similarity differed significantly among clusters (Kruskal-Wallis test, P < 0.05; **Supplementary Table 18** and **Fig. 6a**). In contrast, within-cluster variation was generally low: 43 of the 53 clusters had an interquartile range (IQR) of sequence similarity below 0.01, indicating high sequence consistency among samples within the same cluster. This pronounced difference between inter-cluster and intra-cluster resulted in distinct sequence similarity peaks for individual clusters **(Fig. 6a** and **i** panels of **Supplementary Fig. 2-18)**, with clusters sharing similar HOR compositions generally exhibiting more similar flanking sequences. For example, chromosome 19, which contained six centromere clusters, showed a maximum difference of 0.025 between cluster median sequence similarities, whereas the within-cluster IQRs ranged from 0.0004 to 0.0013 (left panel of **Fig. 6a** and **Supplementary Table 18**).

**Fig. 6.**
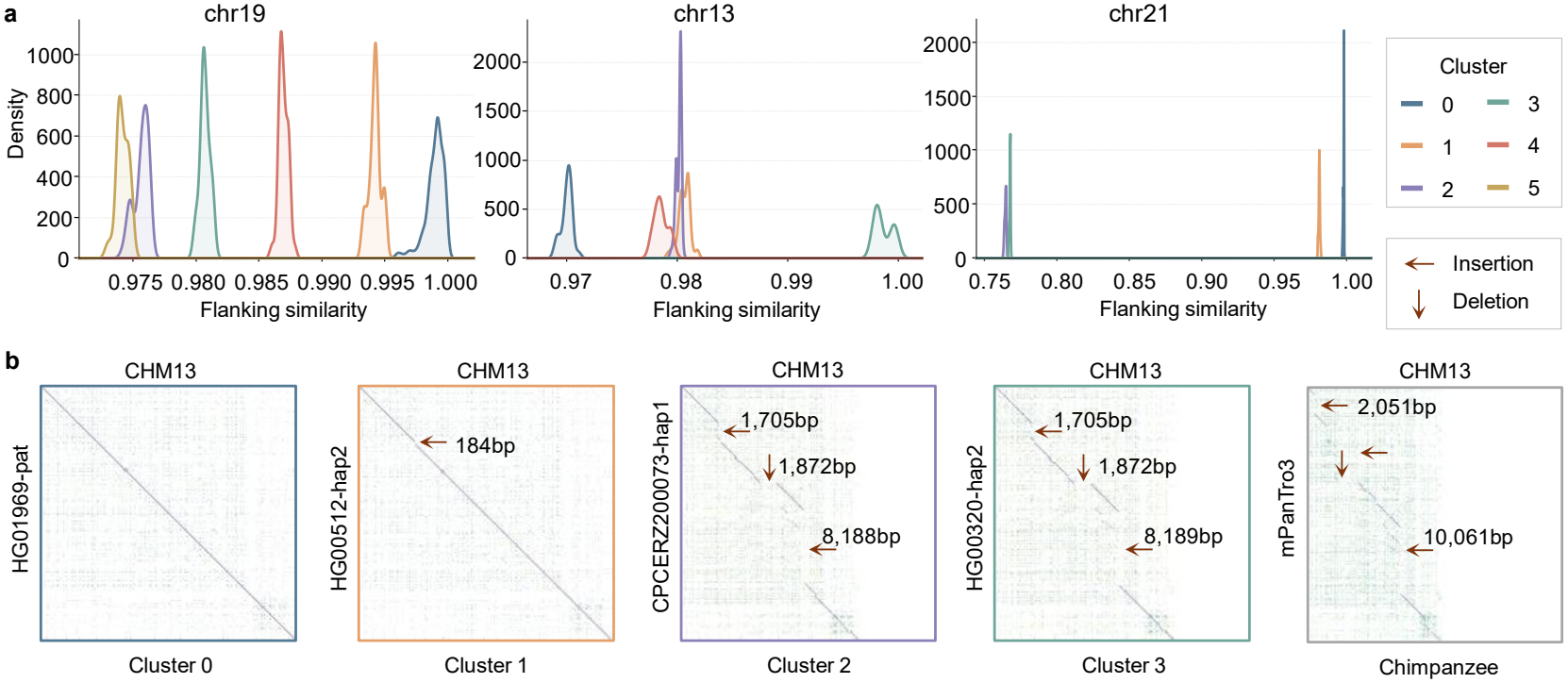
Differences of flanking monomeric sequence among centromere clusters. **a,** Differences in flanking sequence similarity among centromere clusters, illustrated by three examples from chromosomes 19, 13 and 21. Samples from different clusters formed distinct similarity peaks, with clusters sharing similar HOR architectures exhibiting closer sequence similarity to each other than to other clusters. **b,** Structural differences in flanking monomeric sequences on chromosome 21 among the four centromere clusters and the chimpanzee genome. Large insertions and deletions were observed in clusters 2 and 3, as well as in the chimpanzee genome.

We next investigated whether these differences extended beyond nucleotide-level polymorphisms to larger-scale structural variations. Chromosome 21 provided a representative example. Clusters 2 and 3, which were characterized by the emergence of HOR variants **(Supplementary Fig. 18a)**, exhibited substantially lower monomeric sequence similarity (median, 0.765 and 0.768, respectively) than clusters 0 and 1 (median 0.998 and 0.981, respectively; Mann-Whitney U test, P < 0.05; right panel of **Fig. 6a** and **Supplementary Table 18**). Further analysis identified one large deletion (1,872bp) and two large insertions (1,705bp and 8,188bp) in the corresponding flanking regions **(Fig. 6b)**. These structural variants were absent from clusters 0 and 1, which harbored only the canonical HOR.

Together, these findings demonstrated the high concordance between centromere clusters and variation in their flanking monomeric sequences at both the nucleotide polymorphism and structural variant levels. Therefore, flanking monomeric sequences could provide informative evolutionary contexts for centromere clusters

#### Evolutionary relationships of centromere clusters

Within these maximum-likelihood phylogenetic trees, we identified seven chromosomes (6, 7, 9, 13, 17, 19 and 21) and 31 centromere clusters were strictly monophyletic (**Supplementary Table 19**), where samples from each cluster formed a distinct clade. These monophyletic clusters provided clear evidence of evolutionary divergence among distinct centromere architectures. For example, on chromosome 9 **(Fig. 7a)**, clusters 0 and 1, distinguished by the absence or presence of HOR array duplication, respectively, formed two separate monophyletic clades, with an estimated divergence time of approximately 0.218 Ma. This result suggested that the centromere evolution divergence was accompanied by the emergence of the duplicated HOR architecture. In contrast, chromosomes with non-monophyletic clades exhibited more complex phylogenetic relationships among centromere clusters. On chromosome 10 **(Fig. 7b)**, cluster 0, which retained only the canonical HOR, diverged earlier from the lineage containing clusters 1-3, which contained HOR variants. Within the latter lineage, cluster 1 showed a lower frequency of the 8-mer HOR variant (S1C10H1L.1-2_5-8, **Fig. 4a**), whereas this variant was more prevalent in clusters 2 and 3. This phylogenetic tree revealed the possibility that the centromere architecture represented by cluster 1 retained an ancestral-like state from which the more variant-enriched architectures observed in clusters 2 and 3 subsequently diversified.

**Fig. 7.**
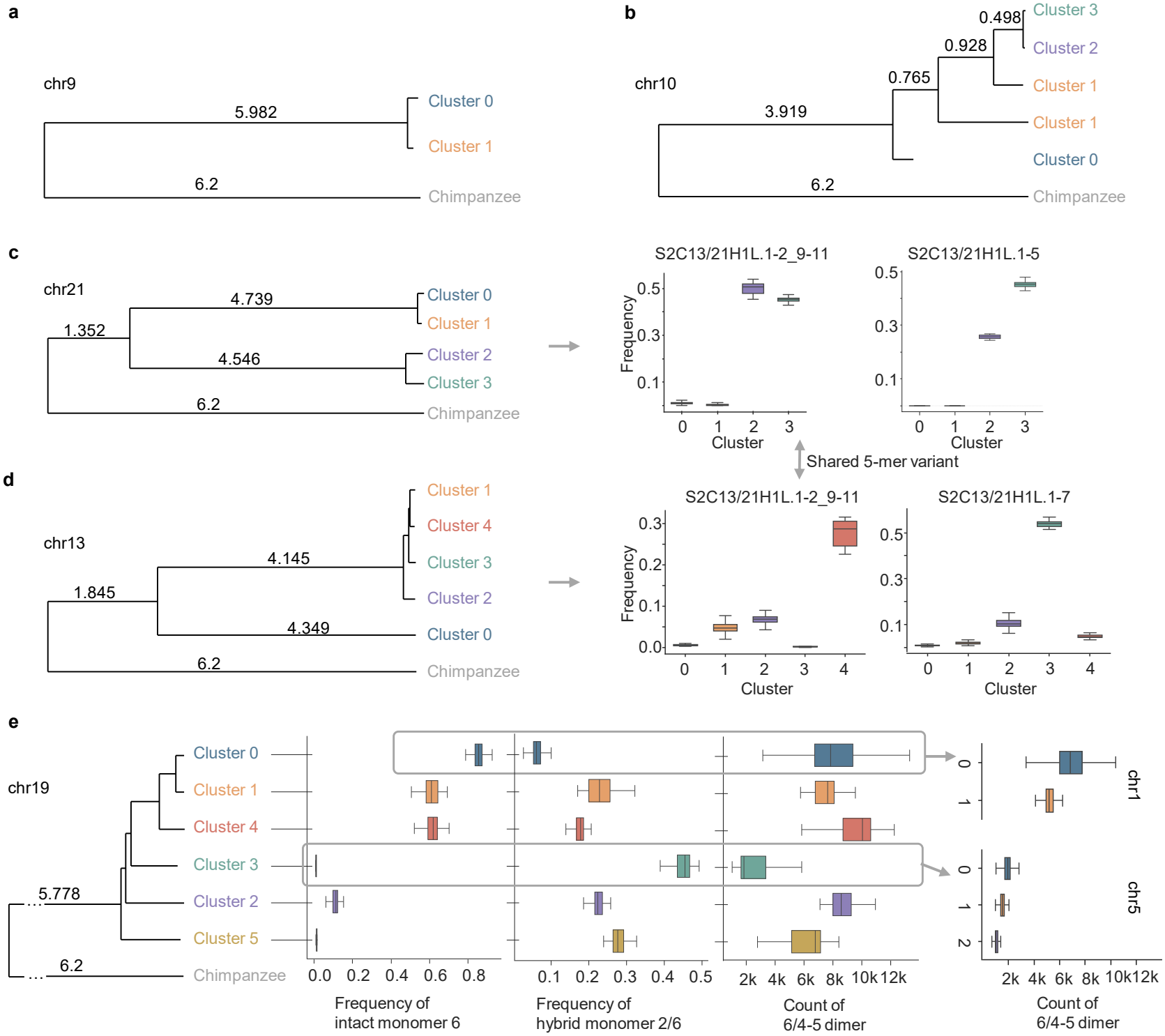
Phylogenetic relationships among centromere clusters. **a,** Phylogenetic tree constructed on chromosome 9, showing that all centromere clusters formed distinct monophyletic clades. **b,** Phylogenetic tree constructed on chromosome 10, including the earlier divergence of cluster 0 from the lineage comprising clusters 1-3. **c,** Phylogenetic tree of chromosome 21 (left) and differences in HOR variant frequencies among the four centromere clusters (right). **d,** Phylogenetic tree of chromosome 13 (left) and differences in HOR variant frequencies among the five centromere clusters (right). **e,** Phylogenetic tree of chromosome 19 (left). The frequencies (middle) of intact monomer 6 and hybrid monomer 2/6, together with the copy numbers of the 6/4-5 dimer, provide additional evidence for potential evolutionary relationships with centromere clusters on chromosomes 1 and 5 (right). Boxplots are defined as described in **Methods**.

We next focused on chromosomes sharing homologous HOR arrays. Chromosomes 13 and 21, which shared the S2C13/21H1L HOR array, exhibited clear monophyletic clades of centromere clusters and particularly deep divergence among their phylogenetic lineages **(Fig. 7c-d)**. On chromosome 21, clusters 0-1 and clusters 2-3 formed two distinct monophyletic groups, with their major divergence estimated at approximately 4.85 Ma (left panel of **Fig. 7c**). Further examination of the flanking sequences revealed similar insertions and deletions between the chimpanzee genome and chromosome 21 clusters 2-3, whereas clusters 0-1 showed greater structural similarity to CHM13 **(Fig. 6b)**. These observations raised the possibility that clusters 2-3 retained ancestral-like structural features that were subsequently lost in the lineage leading to clusters 0-1. A similar pattern was observed on chromosome 13, where cluster 0 diverged from clusters 1-4 approximately 4.36 Ma **(Fig. 7d)**. Notably, chromosome 21 clusters 0-1 and chromosome 13 cluster 0 shared a similar HOR architecture (right panels of **Fig. 7c and 7d**) and lacked the HOR variants (e.g. 5-mer variant S2C13/21H1L.1-2_9-11), which were prevalent in chromosome 21 clusters 2-3 and chromosome 13 clusters 1-4. Given the proposed common origin of chromosomes 13 and 21 from an ancestral chromosome^15,37^, these phylogenetic and structural similarities raised the possibility that chromosome 13 cluster 0 and chromosome 21 clusters 0-1 shared related ancestral centromeric architectures, whereas chromosome 13 clusters 1-4 shared a closer evolutionary relationship with chromosome 21 clusters 2-3.

Chromosomes 1, 5 and 19 provided another representative case, where the chromosome 19 was considered as an original site^15^. The intact monomer 6, hybrid monomer 2/6 and 6/4-5 dimer were considered as key evidence for ancestral inference of the three chromosomes. Within chromosome 19, clusters 5, 2 and 3 occupied the earliest-diverging branches and harbored substantially lower frequencies of intact monomer 6 while higher frequencies of hybrid monomer 2/6 than the more recently diverged clusters 4, 1 and 0 (**Fig. 7e**). On chromosome 1, both clusters 0 and 1 showed prevalent intact monomer 6 but lack of hybrid monomer 2/6, whereas chromosome 5 exhibited the opposite. The 6/4-5 dimer copy numbers provided further relationship evidence between the centromere clusters from the three chromosomes (right panel of **Fig. 7e and Supplementary Table 20**). Taken together, these results suggested that chromosomes 1 and 5 were associated with distinct evolutionary lineages from chromosome 19: chromosome 1 might share a closer evolutionary relationship with chromosome 19 cluster 0, supported by evidence that they shared high frequency of intact monomer 6, low frequency of hybrid monomer 2/6 and comparable 6/4-5 dimer copy numbers (Median 6,322 and 7,850, respectively; **Supplementary Table 20**). Conversely, chromosome 5 could be more closely related to chromosome 19 cluster 3, as reflected by their low frequency of intact monomer 6, high frequency of hybrid monomer 2/6 and similar 6/4-5 dimer copy numbers (Median 1,715 and 1,831, respectively; **Supplementary Table 20**).

## Discussion

In this study, we presented a population-scale characterization of human centromeres based on 23,540 complete centromere sequences from CPC2, HPRC2 and HGSVC3, substantially expanding the scale of centromere analysis. Rather than focusing primarily on individual centromeric variants, we developed Principal HOR Analysis (PHA) to identify major centromere clusters across human populations. Using this framework, we identified 60 distinct centromere clusters across the genome, revealing extensive diversity in centromere architectures and their population distribution and epigenetic implications. We further showed that these centromere clusters were associated with variation and divergence in their flanking monomeric sequences, providing insights into potential evolutionary relationships among centromere clusters. Together, these findings established an integrated framework for characterizing human centromeres and exploring their function implications as well as evolutionary history.

Human centromeres exhibit extensive sequence diversity. Although recent advances in telomere-to-telomere genome assembly have enabled comprehensive characterization of this diversity, identifying recurrent centromere architectures across populations remains challenging. One major obstacle is the abundance of rare and sample-specific HOR variants, which makes it difficult to distinguish recurrent patterns from individual-level variation. Our results demonstrate that the composition, frequency and arrangement of principal HORs provide effective features for identifying recurrent centromere architectures across large-scale genomic datasets. By focusing on these easy-to-get characteristics of principal HORs rather than requiring elaborate sequence alignments, PHA also avoids the computational burden and potential alignment artifacts associated with comparing highly repetitive centromeric sequences. This feature makes PHA particularly suitable for population-scale analyses, where both the extensive sequence similarity and structural complexity of centromere pose substantial challenges to conventional methods.

In summary, our findings provide new insights into the centromere architectures, population distributions and epigenetic landscapes, while offering a foundation for further investigating the evolutionary origins and functional consequences of human centromeres.

## Methods

### Centromere annotation and quantification

We annotated αSat sequences using an HMM-based approach that integrated two established pipelines, HumAS-HMMER_for_AnVIL and StV. To enable efficient annotation of the large-scale dataset, we implemented the following six-step workflow.

(1) **Scaffolding of candidate chromosome sequences.** For each sample, RagTag (v2.1.0)^38^ was used with default parameters to order and orient assembled contigs into chromosome-level sequences based on alignment to the CHM13 reference genome. Gaps between adjacent contigs were filled with 100bp stretches of Ns to generate chromosome-level sequences.
(2) **Identification of candidate αSat regions.** We first performed a rapid search for αSat sequences on each chromosome-level sequence using HMMER (v3.4)^39^ and the consensus αSat HMM profile from the Dfam database (DF_ALR_DF000000029.hmm). We used nhmmer with the following command options: --notextw --noali --dna --tblout. Adjacent annotated intervals separated by less than 10 kb were merged using BEDTools^40^ (v2.31.1; bedtools merge -d 10000). Finally, candidate αSat regions were defined by extending the merged results by 1 Mb in both directions.
(3) **Identification of complete centromere sequences.** For each chromosome, we examined whether the candidate αSat region contained any sequence gaps introduced during the RagTag scaffolding step. Candidate αSat regions without such gaps were retained as complete centromere sequences for analyses.
(4) **Monomer annotation and αSat length calculation.** We performed detailed monomer-level annotation within the candidate αSat regions using the HumAS-HMMER_for_AnVIL pipeline (https://github.com/fedorrik/HumAS-HMMER_for_AnVIL) with the latest HMM profiles for human HOR monomers (AS-HORs-hmmer3.4-071024.hmm). To accelerate annotation, each chromosome was analyzed in parallel using the corresponding set of monomer HMM profiles. Finally, the αSat length for each chromosome was calculated as the sum of the lengths of all annotated monomer intervals without merging adjacent annotations.
(5) **HOR annotation and frequency calculation.** Based on the monomer-level annotation results, we applied StV (https://github.com/fedorrik/stv) with default settings to identify and annotate HORs. HOR frequencies were calculated from the StV output file stv_stats.tsv, which reported the occurrence number of each HOR type and the total number of HORs identified. For each HOR type, frequency was calculated as its number of occurrences divided by the total number of HORs.
(6) **Annotation of other satellite sequences and transposable elements.** We further annotated the candidate αSat regions using RepeatMasker (http://www.repeatmasker.org, v4.2.3; -engine rmblast -species human) to identify non-αSat satellite sequences and transposable elements, including SINEs and LINEs. To identify HSat1A sequences on chromosome 4, we followed the annotation strategy established for the T2T-CHM13 genome^15^. Specifically, RepeatMasker annotations labeled as SAR were classified as HSat1A, whereas those labeled as HSATI were classified as HSat1B.

### Principal HORs Analysis (PHA)

To characterize major centromere architectures and clusters in the population-scale dataset, rather than focusing on individual diversities, we identified principal HORs as HOR occurring at a frequency of >10% in at least 10 samples. These principal HORs were subsequently used for centromere cluster identification and validation.

(1) **PHA plots for centromere cluster identification.** For each chromosome, we generated pairwise HOR-frequency scatterplots using all combinations of principal HORs. In each plot, the x- and y-axes represented the frequencies of the two corresponding HOR types, and each sample was positioned according to its frequencies of these HORs. Similar to conventional scatterplots used to visualize sample distributions in Principal Component Analysis (PCA), these plots enabled the identification of groups of samples with similar HOR-frequency profiles. Potential centromere clusters were identified based on the spatial distribution of samples and predefined HOR-frequency thresholds. To refine cluster boundaries, we further applied a boxplot-based outlier filter to each preliminary cluster. Samples identified as outliers based on their HOR-frequency distributions or αSat lengths were excluded from the corresponding clusters.
(2) **PHA trees and distances for centromere cluster validation.** We constructed HOR-symbol phylogenetic trees for each chromosome to independently assess the consistency of centromere clusters defined by PHA plots with their HOR arrangement patterns. First, we established a HOR-to-symbol conversion table, assigning a unique symbol to each HOR type using letters (A-V) and numeric characters (0-9). For each sample, annotated HORs were sorted according to their genomic positions and converted into an ordered string of corresponding symbols, thereby representing the HOR arrangement of each centromere as a symbolic sequence. These sequences were then aligned using MAFFT (v7.526)^41^ with the --text option to enable alignment of non-nucleotide symbolic sequences. Maximum-likelihood phylogenetic trees were subsequently constructed using IQ-TREE (v3.1.3)^42^ in morphological data mode (--seqtype MORPH), with 1,000 ultrafast bootstrap replicates (-B 1000). After that, for each pair of samples, we calculated the tree-based distance, defined as the sum of branch lengths along the path connecting the two samples. Then we used these distances to construct a sample-to-sample distance matrix. Samples were then grouped according to their cluster assignments, and intra-cluster and inter-cluster distances were compared to assess the tree-based separation of different centromere clusters. We also evaluated potential discordance between centromere clusters and tree-based sample groupings. A sample was considered potentially misclassified when it was placed within a branch predominantly occupied by samples assigned to a different cluster. However, when one cluster formed a distinct subclade within a larger clade containing another cluster, this pattern was not considered misclassification.

### Analysis of HOR arrangement in genomic windows

To compare HOR arrangement across samples and centromere clusters, we performed two complementary types of window-based analyses. In the first approach, each HOR array was divided into a fixed number of windows, with the same number of windows used for all samples. For example, we divided each HOR array into 10 windows to compare HOR arrangement across clusters **(Fig. 4b)**. Because each array was partitioned into the same number of windows, corresponding windows could be aligned across samples, facilitating the aggregation of results within each cluster and comparisons between clusters. In the second approach, we divided each HOR array into consecutive, non-overlapping windows of a fixed length, with each window containing 100 HORs **(Fig. 4g)**. Consequently, the number of windows varied among samples according to the number of HORs in each array. This approach enabled us to examine recurrent patterns of HOR arrangement along individual HOR arrays without requiring arrays from different samples to have the same number of windows.

### Detection and characterization of CDRs

We performed CDR analysis using samples from HPRC2. CpG methylation profiles generated from HiFi long reads were obtained from the HPRC Epigenome Browser (https://epigenome.humanpangenome.org/). We first aggregated the methylation data into non-overlapping 5-kb windows and excluded windows that did not overlap with annotated HOR arrays. CDRs were then identified independently for each chromosome using CDR-Finder (v1.0.5)^31^ with default settings (--thr_height_perc_valley 0.34 --thr_prom_perc_valley 0.3 --bp_edge 500000 --extend_edges_std −1). The total CDR length within each HOR array was calculated as the sum of the lengths of all CDR regions identified by CDR-Finder. To characterize the relative positions of CDRs within HOR arrays of different lengths, we normalized the position of each CDR by expressing its distance from the HOR array start as a percentage of the total HOR array length.

### Phylogenetic inference using flanking monomeric sequences

(1) **Extraction of flanking monomeric sequences.** For each chromosome, we first extracted the reference flanking monomeric regions from CHM13 based on the previously published annotations provided by CenMAP^19^ (https://github.com/logsdon-lab/CenMAP). For acrocentric chromosomes (13-15, 21 and 22), the abundance of satellite repeats, segmental duplications and homologous recombination on the p-arms would complicate accurate phylogenetic reconstruction. We therefore extracted only the 20kb monomeric region flanking the HOR array on the q-arm for all chromosomes. For each sample, the corresponding flanking sequences were identified by aligning against the extracted CHM13 flanking sequence using minimap2 (v2.30)^43^ with the parameters -x asm20 --eqx -Y --secondary=no. We calculated an alignment-based similarity score for each alignment as the number of matched bases (the 10th column of the PAF output) divided by the total length of the reference target sequence (the 7th column of the PAF output). For each sample, the sequence with the highest alignment-based similarity score was selected as the corresponding flanking monomeric sequence for downstream analyses.
(2) **Phylogenetic tree construction and divergence-time estimation.** For each chromosome, we collected the flanking monomeric sequences from CHM13, the chimpanzee outgroup genome (mPanTro3)^36^, and all human samples assigned to PHA-defined centromere clusters. We first performed quality control by identifying and removing outlier samples based on the distribution of alignment-based similarity scores across samples, using a boxplot-based approach. The retained sequences were then aligned using MAFFT (v7.526) with the --auto parameter. Maximum-likelihood phylogenetic trees were subsequently constructed using IQ-TREE (v3.1.3), with 1,000 ultrafast bootstrap replicates (-B 1000) and the chimpanzee sequence specified as the outgroup (-o mPanTro3). The best-fitting substitution model was automatically selected by IQ-TREE. To estimate divergence times, we used the least-squares dating (LSD2) method implemented within IQ-TREE to convert the phylogenetic trees into time-calibrated trees. The human-chimpanzee divergence time was set to 6.2 Ma using --date parameter with additional setting --date-tip 0.

### Statistics analysis

(1) **Boxplots.** The boxplot used in this study defines the median (Q2, 50th percentile), first quartile (Q1, 25th percentile) and third quartile (Q3, 75th percentile). The bounds of the box, that is, interquartile range (IQR), of the box plot is between Q1 and Q3. The minima and maxima values are defined as Q1 − 1.5 × IQR and Q3 + 1.5 × IQR, respectively. The whiskers are values between minima and Q1 as well as between Q3 and maxima. Values falling outside the Q1–Q3 range are plotted as outliers of the data.

## Data Availability

The dataset generated in this study, including centromere annotation, HOR frequency profiles, HOR symbol trees, flanking monomeric trees and CDRs, are available at Zenodo (https://doi.org/10.5281/zenodo.24065534).

The use of CPC2 assemblies has been approved by the National Health Commission of the People’s Republic of China (No. 2025BAT01059) and are available at the National Genomics Data Center (https://ngdc.cncb.ac.cn/gwh) under the BioProject PRJCA046231. The HPRC2 assemblies are previously published^20^ and are available at https://data.humanpangenome.org/. The HGSVC3 assemblies are previous published^18^ and are available at https://ftp.1000genomes.ebi.ac.uk/vol1/ftp/data_collections/HGSVC3.

## Code Availability

The scripts for centromere analysis and reproducing the results of this paper are available at GitHub (https://github.com/songbowang125/PHA.git).

## Acknowledgements

This study was supported by Fundamental and Interdisciplinary Disciplines Breakthrough Plan of the Ministry of Education of China (JYB2025XDXM508), the Shenzhen Medical Research Fund (C2503001), the National Natural Science Foundation of China (NSFC) grants (32288101, 32125009, 32430017, 32470649, 32300499, 32270665, 32300495), the Shanghai Science and Technology Commission Program (25JS2810100, 23JS1410100, QNKJ2024023, 24JS2840300). S.X. also gratefully acknowledges the support of Fund of Fudan University and Cao’ejiang Basic Research (24FCB08), the National Key Research and Development Program of China (No. 2023YFC2605400), and the Office of Global Partnerships (Key Projects Development Fund). The CFFF Computing Platform of Fudan University supported the computational work in this study.

## Author contributions

Kai Ye and Shuhua Xu supervised the research. Songbo Wang developed the analysis framework, performed all the centromere analysis and wrote the manuscript. Songyang Li performed data quality checks and preliminary analyses, conducted upstream processing and assembly, and evaluated, validated, and post-processed the 948 assemblies. Weishun Zeng performed data quality checks and preliminary analyses, and conducted upstream processing and assembly. Yang Gao assembled samples and managed CFFF computing resources. Yuhang Cui performed data quality checks and preliminary analyses, and conducted upstream processing. Ziyi Yang assisted in establishing the assembly pipeline. Yu Chai assisted with assembly-quality assessment and human genetic resources filing. Yan Lu managed data production, with contribution of Zhaoqing Yang, and Cheng Quan. Lian Deng oversaw ethics-related matters and coordinated the human genetic resources filing process. Xiaoming Zhang, Yongjun Wang, Huijun Yuan, Gangqiao Zhou, Jiayou Chu, and Li Jin contributed samples and data. Baonan Wang managed data storage and server maintenance. Zhuoyang Shen contributed to the CPC sample-management system. Qi Liu provided data-transfer and logistical support. Yifei Gao and Shaokang Shi contributed to the CPC website. Xia Tang provided data support and server maintenance.

## Chinese Pangenome Consortium (CPC) Members

See also https://pog.fudan.edu.cn/cpc/#/participants

Songyang Li^1,2^, Ziyi Yang^1^, Weishun Zeng^1,2^, Baonan Wang^1^, Cheng Quan^3^, Zhaoqing Yang^4^, Hongpu Chen^1^, Ye He^1^, Yang Gao^1^, Shixuan Zhou^1^, Yu Chai^1^, Zhuoyang Shen^1^, Changjian Du^1^, Qi Liu^1^, Yuhang Cui^2^, Yao Xiao^1^, Chunchun Yuan^5,6,7^, Yu Lu^8^, Lian Deng^1,9^, Yifei Gao^1^, Xia Tang^1^, Dezhi Tang^5,6,7^, Guanglin He^8^, Jing Cheng^8^, Fengxiao Bu^8^, Yang Wu^8^, Xiaoming Zhang^10^, Xingming Zhao^11^, Yongqiang Xing^12^, Yongchun Zuo^13^, Kai Ye^14,15,16^, Guojie Zhang^17,18,19^, Xin Jin^20^, Zhibin Hu^21,22^, Jian Yang^23,24^, Feng Zhang^25,26,27^, Zijie Zhang^28^, Qiang Gao^29^, Shaoyuan Wu^30^, Yafei Mao^31^, Lei Li^32^, Minxian Wang^33^, Shunmin He^34^, Xiaofei Yang^14,35,36^, Chaochun Wei^37,38^, Jiang Hu^1^, Zeshan Lin^1^, Xinjiang Tan^39^, Jing Cheng^8,40^, Juncheng Dai^41^, Chao Chen^42^, Jinchen Li^43^, Shaohua Fan^1^, Yingbing Shi^1^, Chuangxue Mao^1^, Guanlin Wang^27^, Chuanchao Wang^1^, Hao Sun^4^, Zihan Lin^1^, Li Jin^1,2^, Chinese Pangenome Consortium (CPC)#, Yongjun Wang^5,6,7,44^, Huijun Yuan^8^, Gangqiao Zhou^3^, Yan Lu^1^, Jiayou Chu^4^, Shuhua Xu^1,2,12^

^1^State Key Laboratory of Genetics and Development of Complex Phenotypes, Center for Evolutionary Biology, School of Life Sciences, Fudan University, Shanghai 200438, China

^2^Human Phenome Institute, Zhangjiang Fudan International Innovation Center, Fudan University, Shanghai 201203, China

^3^State Key Laboratory of Medical Proteomics, National Center for Protein Sciences at Beijing, Beijing Institute of Radiation Medicine, Beijing, 100850, P. R. China

^4^Department of Medical Genetics, Institute of Medical Biology, Chinese Academy of Medical Sciences, Kunming 650118, Yunnan, China

^5^Longhua Hospital, Shanghai University of Traditional Chinese Medicine, Shanghai, China

^6^Key Laboratory, Ministry of Education of China, Shanghai, China

^7^Spine Institute, Shanghai Academy of Traditional Chinese Medicine, Shanghai, China

^8^Institute of Rare Diseases, West China Hospital of Sichuan University, Sichuan University

^9^Ministry of Education Key Laboratory of Contemporary Anthropology, Fudan University, Shanghai 201203, China

^10^State Key Laboratory of Genetic Resources and Evolution, Kunming Institute of Zoology, Chinese Academy of Sciences, Kunming 650223, China

^11^Institute of Science and Technology for Brain-Inspired Intelligence, Ministry of Education Key (MOE) Laboratory of Computational Neuroscience and Brain-Inspired Intelligence, MOE Frontiers Center for Brain Science Fudan University, Shanghai 200437, China

^12^Inner Mongolia Key Laboratory of Life Health and Bioinformatics, School of Life Science and Technology, Inner Mongolia University of Science and Technology, Baotou 014010, China

^13^State Key Laboratory of Reproductive Regulation and Breeding of Grassland Livestock, Institutes of Biomedical Sciences, School of Life Sciences, Inner Mongolia University, Hohhot 010021, China

^14^MOE Key Lab for Intelligent Networks & Networks Security, Faculty of Electronic and Information Engineering, Xi’an Jiaotong University, Xi’an, China

^15^School of Automation Science and Engineering, Faculty of Electronic and Information Engineering, Xi’an Jiaotong University, Xi’an, China

^16^School of Life Science and Technology, Xi’an Jiaotong University, Xi’an, China

^17^Center for Evolutionary & Organismal Biology, School of Medicine, Zhejiang University

^18^University of Copenhagen and Kunming Institute of Zoology

^19^Royal Danish Academy of Sciences & Letters

^20^Beijing Genomics Insitute, Shenzhen

^21^State Key Laboratory of Reproductive Medicine, Nanjing Medical University, Nanjing, China

^22^Jiangsu Key Lab of Cancer Biomarkers, Prevention and Treatment, Collaborative Innovation Center for Cancer Personalized Medicine, Center for Global Health, School of Public Health, Nanjing Medical University, Nanjing, China

^23^School of Life Sciences, Westlake University, Hangzhou, China

^24^Westlake Laboratory of Life Sciences and Biomedicine, Hangzhou, China

^25^Obstetrics and Gynecology Hospital, NHC Key Laboratory of Reproduction Regulation (Shanghai Institute of Planned Parenthood Research), State Key Laboratory of Genetic Engineering at School of Life Sciences, Fudan University, 200011, Shanghai, China

^26^Shanghai Key Laboratory of Female Reproductive Endocrine-Related Diseases, Shanghai, 200011, China

^27^Institute of Metabolism and Integrative Biology, Fudan University, 200438, Shanghai, China

^28^Bio-X Center for Interdisciplinary Innovation, Yunnan University

^29^Department of Liver Surgery and Transplantation, Liver Cancer Institute, Zhongshan Hospital, Fudan University, and Key Laboratory of Carcinogenesis and Cancer Invasion of Ministry of Education, 180 Fenglin Road, Shanghai 200032, China.

^30^Jiangsu Key Laboratory of Phylogenomics & Comparative Genomics, International Joint Center of Genomics of Jiangsu Province School of Life Sciences, Jiangsu Normal University, Xuzhou, China

^31^Bio-X Institutes, Key Laboratory for the Genetics of Developmental and Neuropsychiatric Disorders, Ministry of Education, Shanghai Jiao Tong University, Shanghai, China

^32^Shenzhen Bay Laboratory

^33^Beijing Institute of Genomics, Chinese Academy of Sciences

^34^Key Laboratory of Epigenetic Regulation and Intervention, Institute of Biophysics, Chinese Academy of Sciences, Beijing 100101, China

^35^School of Computer Science and Technology, Faculty of Electronic and Information Engineering, Xi’an Jiaotong University, Xi’an, China

^36^Genome Institute, The First Affiliated Hospital of Xi’an Jiaotong University, Xi’an, China

^37^School of Life Sciences and Biotechnology, Shanghai Jiao Tong University, Shanghai, China

^38^Shanghai Center for Bioinformation Technology, Shanghai, China

^39^Shanghai Institute of Nutrition and Health, CAS

^40^Center for Archaeological Science, Sichuan University, Chengdu 610000, China ^41^Department of Epidemiology, School of Public Health, Nanjing Medical University ^42^Central South University

^43^National Clinical Research Center for Geriatric Disorders, Department of Geriatrics, Xiangya Hospital, Central South University

^44^Shanghai University of Traditional Chinese Medicine, Shanghai, China.

## References

1. Henikoff, S., Ahmad, K. & Malik, H.S. The centromere paradox: Stable inheritance with rapidly evolving DNA. Science 293, 1098–1102 (2001).

2. McKinley, K.L. & Cheeseman, I.M. The molecular basis for centromere identity and function. Nature Reviews Molecular Cell Biology 17(2016).

3. Barra, V. & Fachinetti, D. The dark side of centromeres: types, causes and consequences of structural abnormalities implicating centromeric DNA. Nature Communications 9(2018).

4. Paul, S. et al. Centromere defects, chromosome instability, and cGAS-STING activation in systemic sclerosis. Nature Communications 13(2022).

5. Mastrorosa, F.K. et al. Complete chromosome 21 centromere sequencing of families with Down syndrome. American Journal of Human Genetics 113, 1381–1398 (2026).

6. Rudd, M.K. & Willard, H.F. Analysis of the centromeric regions of the human genome assembly. Trends in Genetics 20, 529–533 (2004).

7. Eichler, E.E., Clark, R.A. & She, X.W. An assessment of the sequence gaps: Unfinished business in a finished human genome. Nature Reviews Genetics 5, 345–354 (2004).

8. Nurk, S. et al. The complete sequence of a human genome. Science 376, 44–+ (2022).

9. Suzuki, Y., Myers, E.W. & Morishita, S. Rapid and ongoing evolution of repetitive sequence structures in human centromeres. Science Advances 6(2020).

10. Jain, M. et al. Linear assembly of a human centromere on the Y chromosome. Nature Biotechnology 36, 321–+ (2018).

11. Cheng, H.Y., Concepcion, G.T., Feng, X.W., Zhang, H.W. & Li, H. Haplotype-resolved de novo assembly using phased assembly graphs with hifiasm. Nature Methods 18, 170–+ (2021).

12. Rautiainen, M. et al. Telomere-to-telomere assembly of diploid chromosomes with Verkko. Nature Biotechnology 41, 1474–+ (2023).

13. Logsdon, G.A. et al. The structure, function and evolution of a complete human chromosome 8. Nature 593, 101–+ (2021).

14. Miga, K.H. et al. Telomere-to-telomere assembly of a complete human X chromosome. Nature 585, 79–+ (2020).

15. Altemose, N. et al. Complete genomic and epigenetic maps of human centromeres. Science 376, 56–+ (2022).

16. Logsdon, G.A. et al. The variation and evolution of complete human centromeres. Nature 629(2024).

17. Wang, B. et al. A Telomere-to-telomere Diploid Reference Genome and Centromere Structure of the Chinese Quartet. Genomics Proteomics & Bioinformatics 23(2025).

18. Logsdon, G.A. et al. Complex genetic variation in nearly complete human genomes. Nature 644(2025).

19. Gao, S.H. et al. A global view of human centromere variation and evolution. Nature (2026).

20. Lucas, J.K., et al. HPRC2: A human pangenome reference with near-complete coverage of common genetic variation. bioRxiv, 2026.07.21.739710 (2026).

21. Liao, W.W. et al. A draft human pangenome reference. Nature 617, 312–+ (2023).

22. Sun, Y. et al. Multidimensional variation and population stratification across 8000 complete human centromeres. bioRxiv, 2026.07.22.740206 (2026).

23. McNulty, S.M. & Sullivan, B.A. Alpha satellite DNA biology: finding function in the recesses of the genome. Chromosome Research 26, 115–138 (2018).

24. Koga, A. et al. Evolutionary Origin of Higher-Order Repeat Structure in Alpha-Satellite DNA of Primate Centromeres. DNA Research 21, 407–415 (2014).

25. Miga, K.H. & Alexandrov, I.A. Variation and Evolution of Human Centromeres: A Field Guide and Perspective. Annual Review of Genetics, Vol 55 55, 583–602 (2021).

26. Suzuki, Y. & Morishita, S. The time is ripe to investigate human centromeres by long-read sequencing. DNA Research 28(2021).

27. Minton, K. Tandem repeat variation of human centromeres. Nature Reviews Genetics 25, 455–455 (2024).

28. Eizenga, J. et al. Pangenome alignment reveals global diversity and evolution of human centromeric regions. bioRxiv, 2026.09.03.749043 (2026).

29. Shiraishi, Y. et al. Rare k-mers reveal centromere haplogroups underlying human diversity and cancer translocations. Cell (2026).

30. Uralsky, L.I. et al. Classification and monomer-by-monomer annotation dataset of suprachromosomal family 1 alpha satellite higher-order repeats in hg38 human genome assembly. Data in Brief 24, 103708 (2019).

31. Mastrorosa, F.K. et al. Identification and annotation of centromeric hypomethylated regions with CDR-Finder. Bioinformatics 40(2024).

32. Gershman, A. et al. Epigenetic patterns in a complete human genome. Science 376, 58–+ (2022).

33. Hoyt, S.J. et al. From telomere to telomere: The transcriptional and epigenetic state of human repeat elements. Science 376, 57–+ (2022).

34. Wang, Y.C., Lu, D.S., Chung, Y.J. & Xu, S.H. Genetic structure, divergence and admixture of Han Chinese, Japanese and Korean populations. Hereditas 155(2018).

35. Liu, D. et al. Extensive Ethnolinguistic Diversity in Vietnam Reflects Multiple Sources of Genetic Diversity. Molecular Biology and Evolution 37, 2503–2519 (2020).

36. Yoo, D. et al. Complete sequencing of ape genomes. Nature 641(2025).

37. Guarracino, A. et al. Recombination between heterologous human acrocentric chromosomes. Nature 617, 335–+ (2023).

38. Alonge, M. et al. Automated assembly scaffolding using RagTag elevates a new tomato system for high-throughput genome editing. Genome Biology 23(2022).

39. Eddy, S.R. Accelerated Profile HMM Searches. Plos Computational Biology 7(2011).

40. Quinlan, A.R. & Hall, I.M. BEDTools: a flexible suite of utilities for comparing genomic features. Bioinformatics 26, 841–842 (2010).

41. Katoh, K., Misawa, K., Kuma, K. & Miyata, T. MAFFT: a novel method for rapid multiple sequence alignment based on fast Fourier transform. Nucleic Acids Research 30, 3059–3066 (2002).

42. Wong, T.K.F. et al. IQ-TREE 3: phylogenomic inference software using complex evolutionary models. Molecular Biology and Evolution 43(2026).

43. Li, H. Minimap2: pairwise alignment for nucleotide sequences. Bioinformatics 34, 3094–3100 (2018).

