## Supplementary Figures for "Characterizing Major Centromere Clusters across Human Populations"

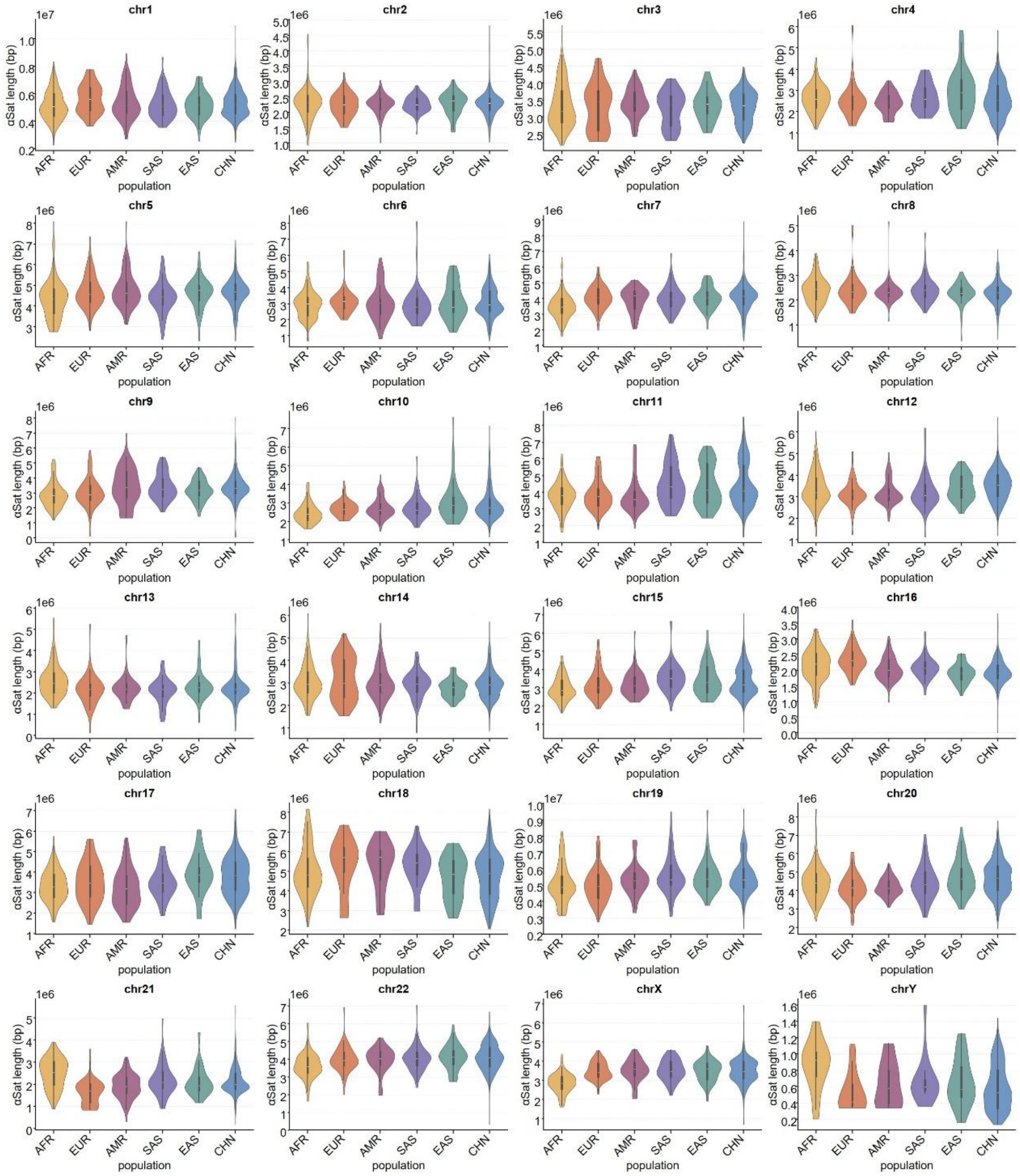



**Supplementary Fig. 1 | αSat comparison among populations and chromosomes.** Boxplots are defined as described in **Methods**.

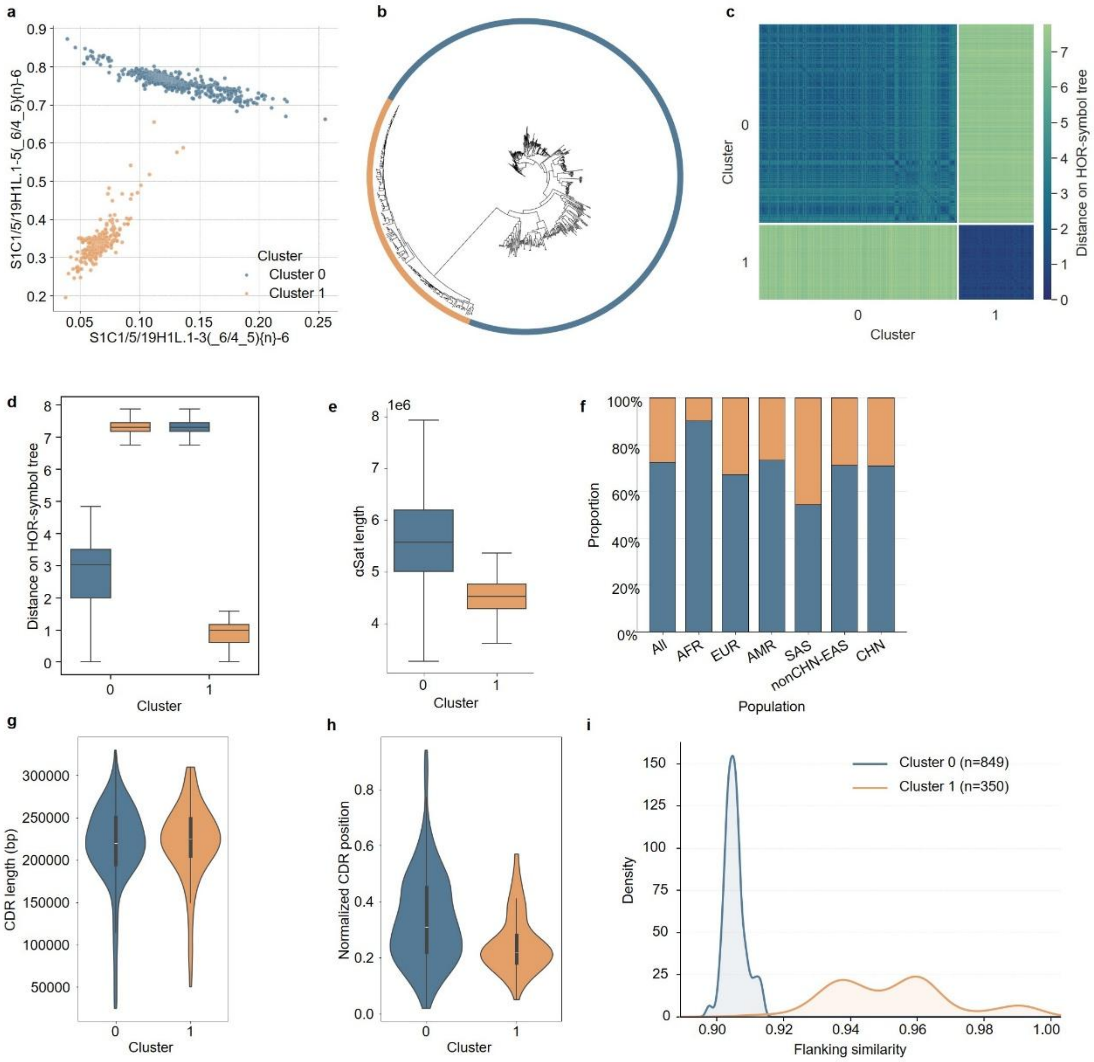


**Supplementary Fig. 2 | Centromere clusters on chromosome 1**. **a,** PHA plots distinguishing the centromere clusters on this chromosome. **b,** HOR-symbol tree constructed on this chromosome. **c,** Heatmap of the pairwise distances calculated from the HOR-symbol tree. **d,** Comparison of pairwise distances within and between centromere clusters in the HOR-symbol tree. **e,** Comparison of αSat lengths among centromere clusters. **f,** Population distributions of centromere clusters. **g,** Comparison of CDR lengths among centromere clusters. **h,** Comparison of CDR positions among centromere clusters. **i,** Differences in flanking sequence similarity among centromere clusters. Boxplots are defined as described in **Methods**.

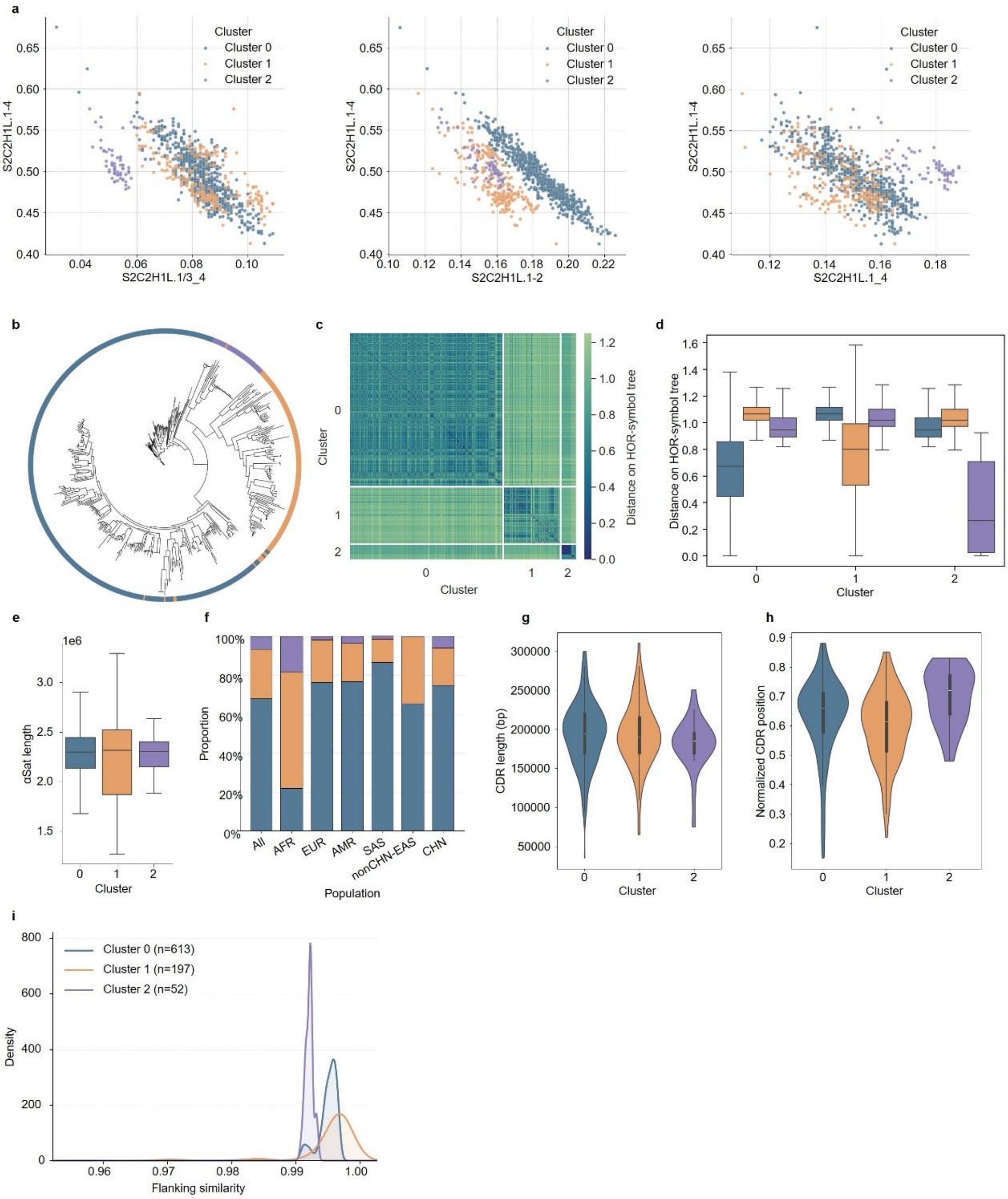


**Supplementary Fig. 3 | Centromere clusters on chromosome 2**. **a,** PHA plots distinguishing the centromere clusters on this chromosome. **b,** HOR-symbol tree constructed on this chromosome. **c,** Heatmap of the pairwise distances calculated from the HOR-symbol tree. **d,** Comparison of pairwise distances within and between centromere clusters in the HOR-symbol tree. **e,** Comparison of αSat lengths among centromere clusters. **f,** Population distributions of centromere clusters. **g,** Comparison of CDR lengths among centromere clusters. **h,** Comparison of CDR positions among centromere clusters. **i,** Differences in flanking sequence similarity among centromere clusters. Boxplots are defined as described in **Methods**.

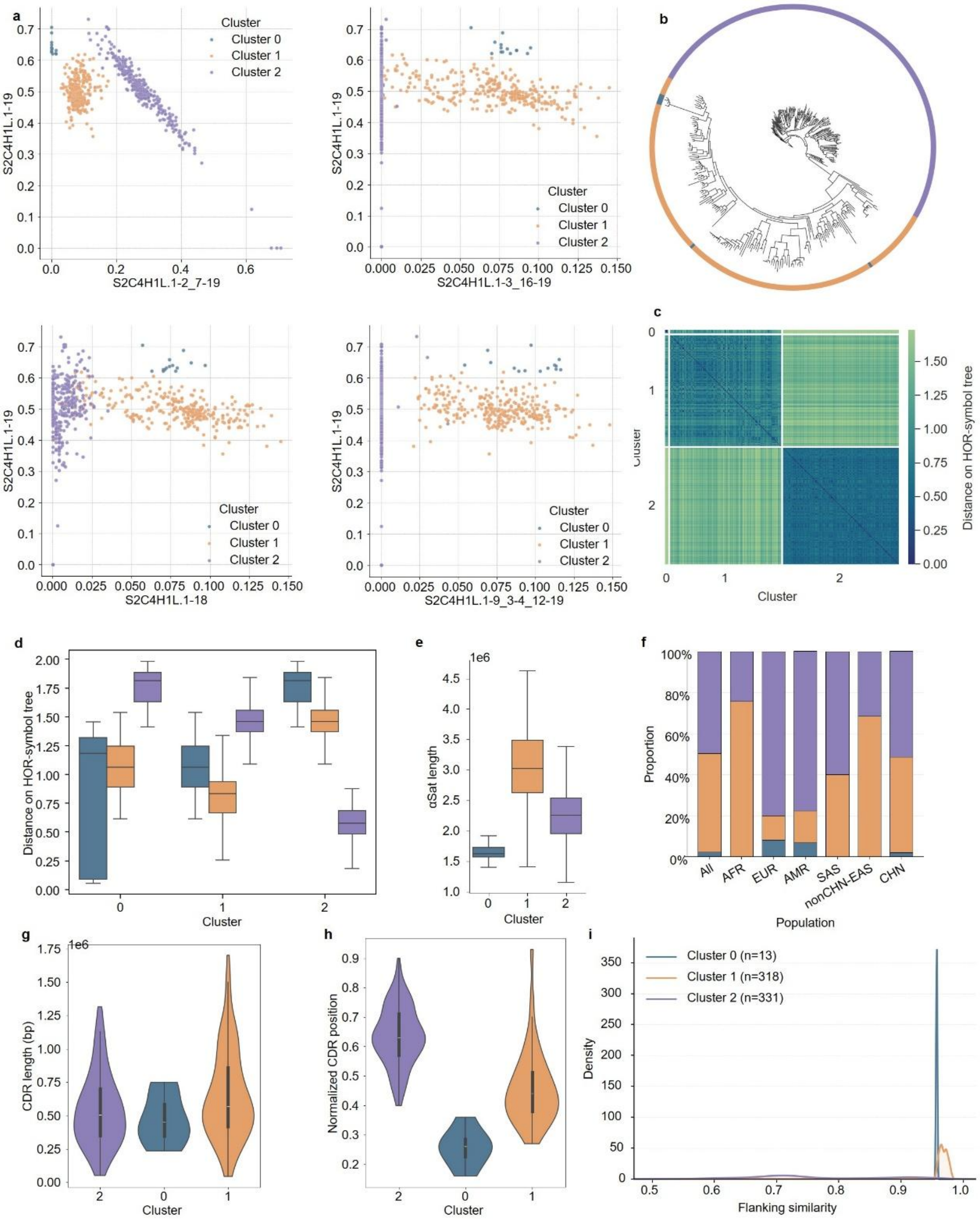


**Supplementary Fig. 4 | Centromere clusters on chromosome 4**. **a,** PHA plots distinguishing the centromere clusters on this chromosome. **b,** HOR-symbol tree constructed on this chromosome. **c,** Heatmap of the pairwise distances calculated from the HOR-symbol tree. **d,** Comparison of pairwise distances within and between centromere clusters in the HOR-symbol tree. **e,** Comparison of αSat lengths among centromere clusters. **f,** Population distributions of centromere clusters. **g,** Comparison of CDR lengths among centromere clusters. **h,** Comparison of CDR positions among centromere clusters. **i,** Differences in flanking sequence similarity among centromere clusters. Boxplots are defined as described in **Methods**.

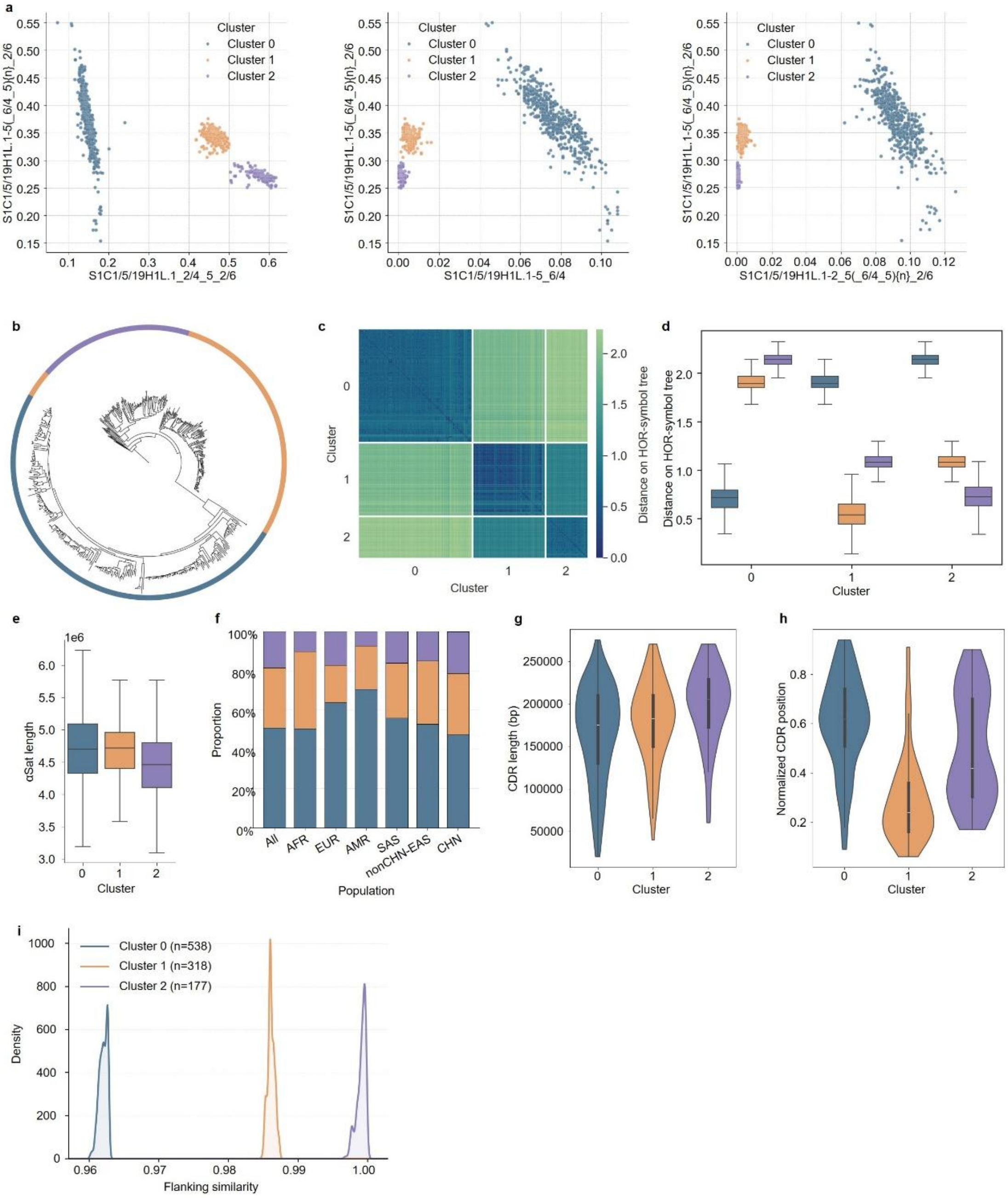


**Supplementary Fig. 5 | Centromere clusters on chromosome 5**. **a,** PHA plots distinguishing the centromere clusters on this chromosome. **b,** HOR-symbol tree constructed on this chromosome. **c,** Heatmap of the pairwise distances calculated from the HOR-symbol tree. **d,** Comparison of pairwise distances within and between centromere clusters in the HOR-symbol tree. **e,** Comparison of αSat lengths among centromere clusters. **f,** Population distributions of centromere clusters. **g,** Comparison of CDR lengths among centromere clusters. **h,** Comparison of CDR positions among centromere clusters. **i,** Differences in flanking sequence similarity among centromere clusters. Boxplots are defined as described in **Methods**.

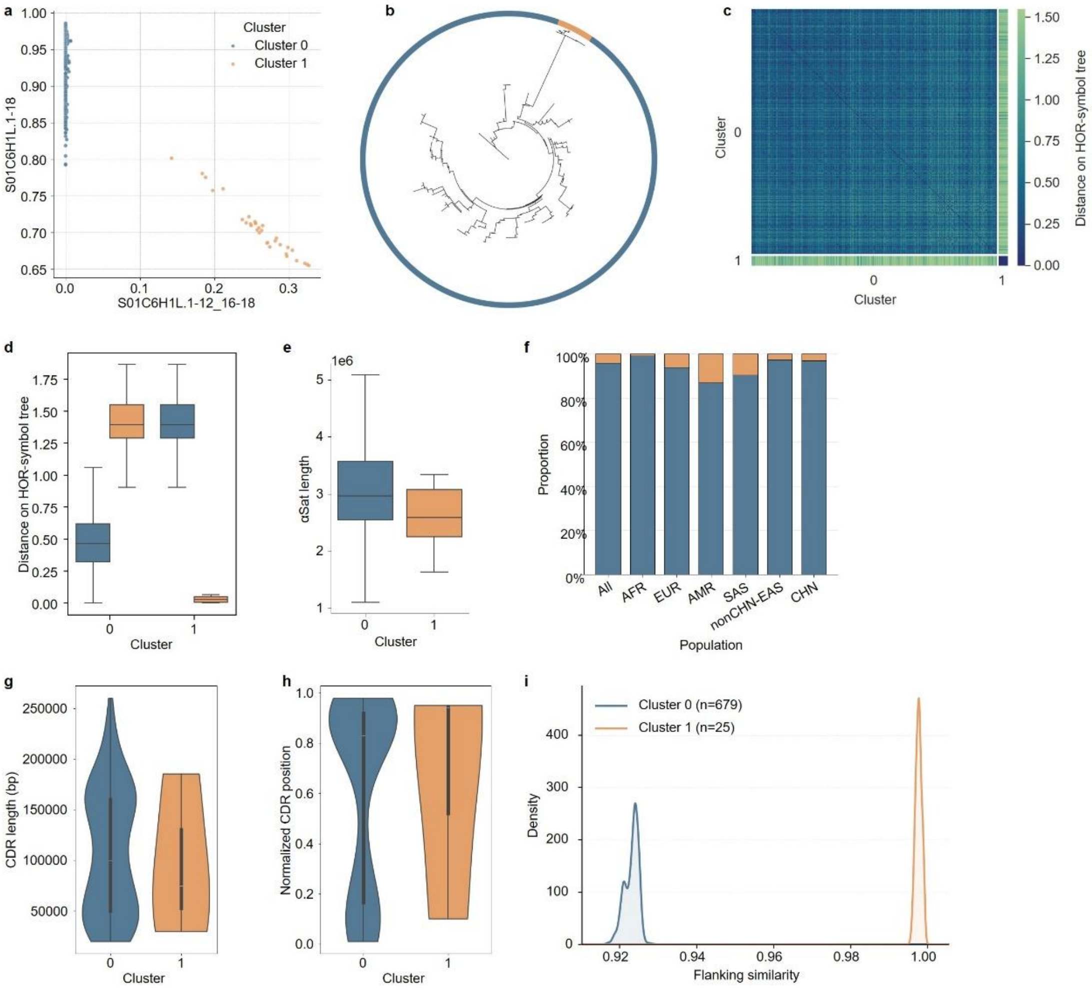



**Supplementary Fig. 6 | Centromere clusters on chromosome 6**. **a,** PHA plots distinguishing the centromere clusters on this chromosome. **b,** HOR-symbol tree constructed on this chromosome. **c,** Heatmap of the pairwise distances calculated from the HOR-symbol tree. **d,** Comparison of pairwise distances within and between centromere clusters in the HOR-symbol tree. **e,** Comparison of αSat lengths among centromere clusters. **f,** Population distributions of centromere clusters. **g,** Comparison of CDR lengths among centromere clusters. **h,** Comparison of CDR positions among centromere clusters. **i,** Differences in flanking sequence similarity among centromere clusters. Boxplots are defined as described in **Methods**.

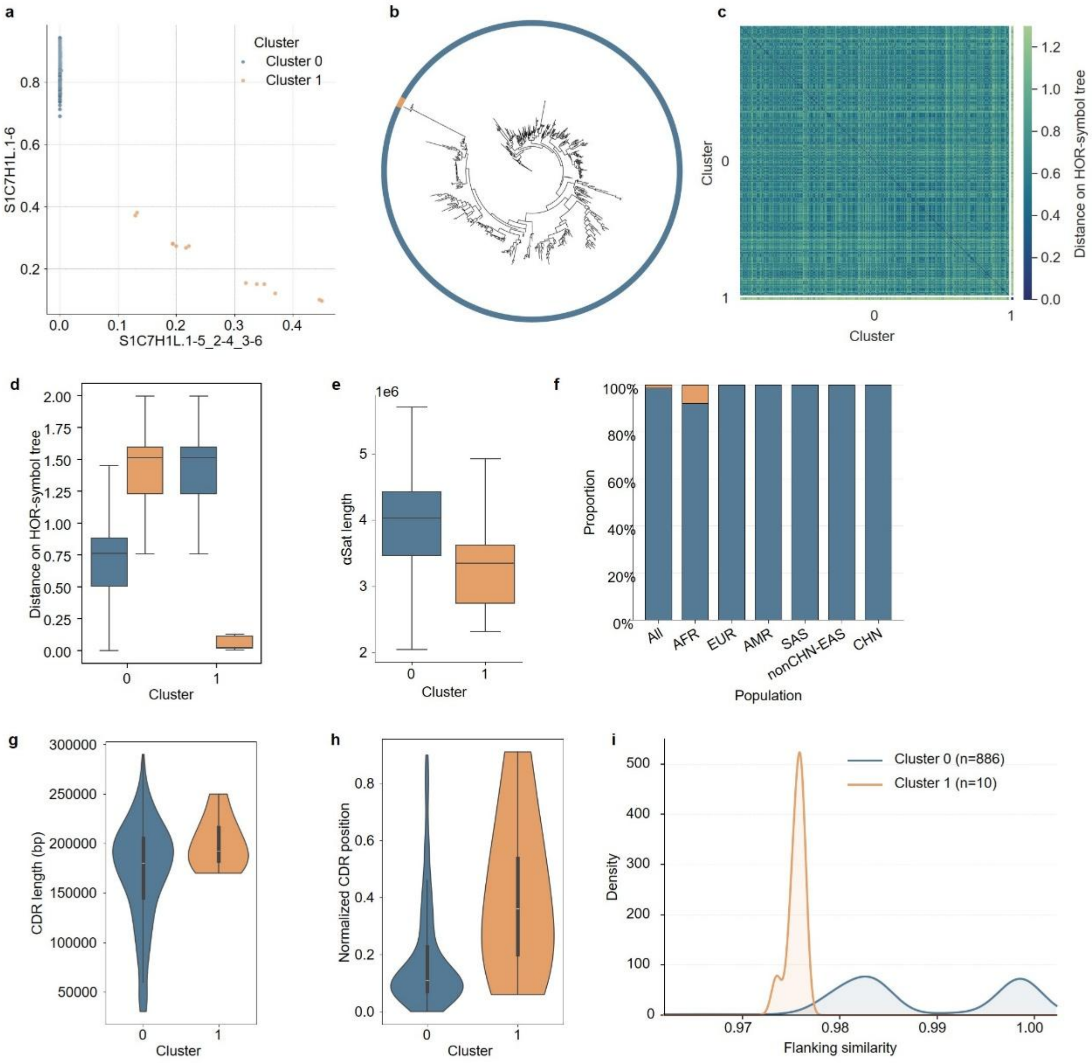


**Supplementary Fig. 7 | Centromere clusters on chromosome 7**. **a,** PHA plots distinguishing the centromere clusters on this chromosome. **b,** HOR-symbol tree constructed on this chromosome. **c,** Heatmap of the pairwise distances calculated from the HOR-symbol tree. **d,** Comparison of pairwise distances within and between centromere clusters in the HOR-symbol tree. **e,** Comparison of αSat lengths among centromere clusters. **f,** Population distributions of centromere clusters. **g,** Comparison of CDR lengths among centromere clusters. **h,** Comparison of CDR positions among centromere clusters. **i,** Differences in flanking sequence similarity among centromere clusters. Boxplots are defined as described in **Methods**.

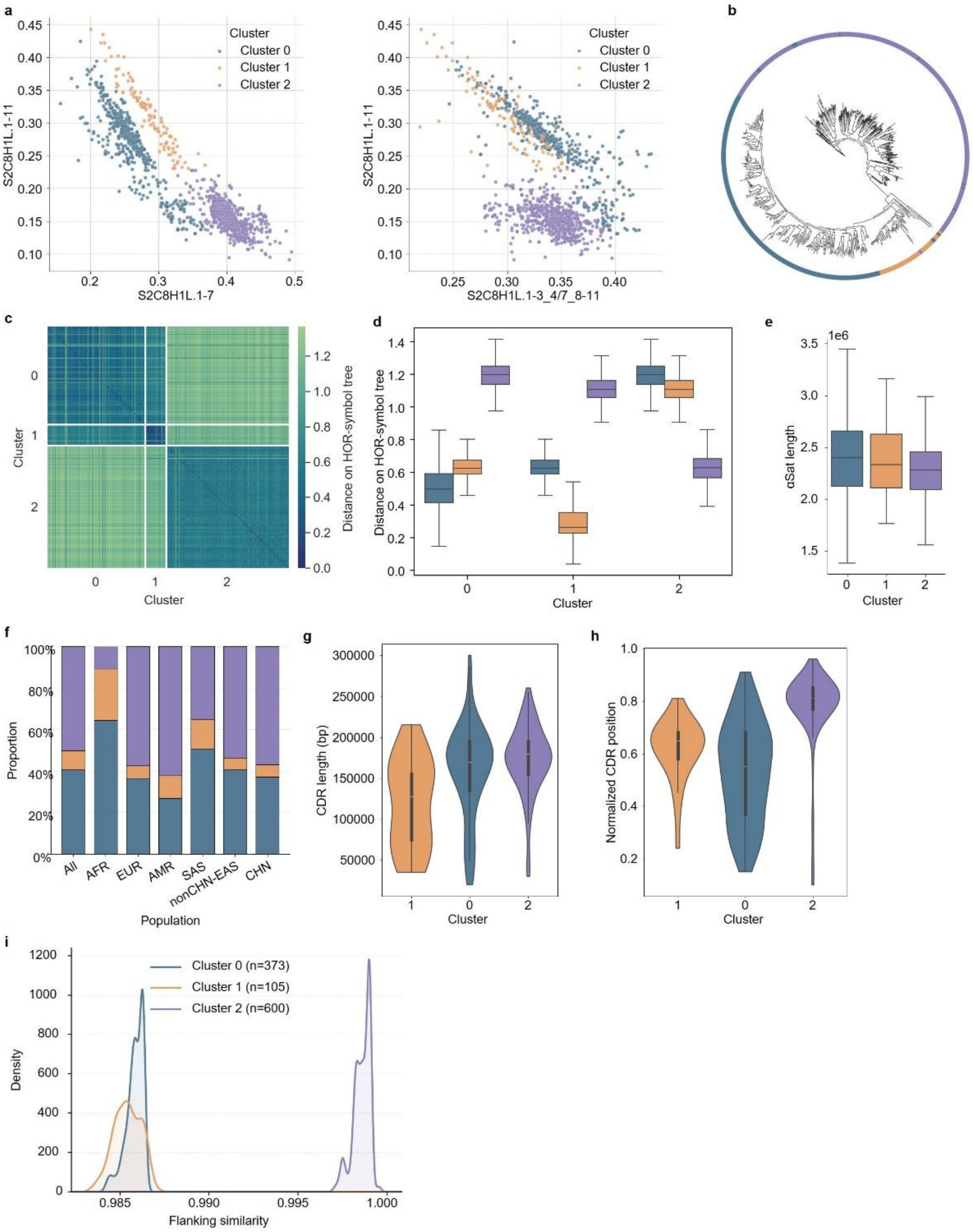


**Supplementary Fig. 8 | Centromere clusters on chromosome 8**. **a,** PHA plots distinguishing the centromere clusters on this chromosome. **b,** HOR-symbol tree constructed on this chromosome. **c,** Heatmap of the pairwise distances calculated from the HOR-symbol tree. **d,** Comparison of pairwise distances within and between centromere clusters in the HOR-symbol tree. **e,** Comparison of αSat lengths among centromere clusters. **f,** Population distributions of centromere clusters. **g,** Comparison of CDR lengths among centromere clusters. **h,** Comparison of CDR positions among centromere clusters. **i,** Differences in flanking sequence similarity among centromere clusters. Boxplots are defined as described in **Methods**.

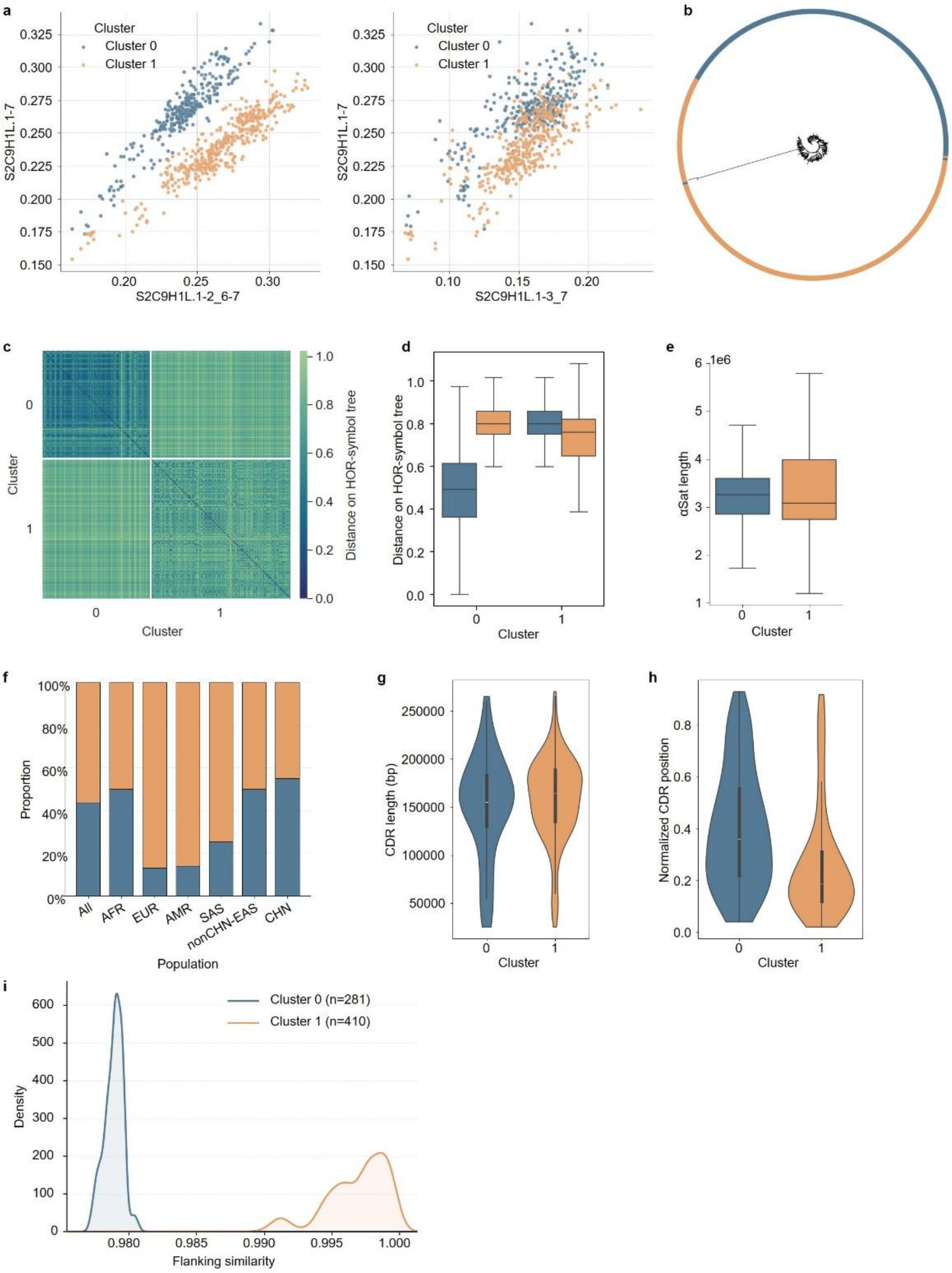


**Supplementary Fig. 9 | Centromere clusters on chromosome 9**. **a,** PHA plots distinguishing the centromere clusters on this chromosome. **b,** HOR-symbol tree constructed on this chromosome. **c,** Heatmap of the pairwise distances calculated from the HOR-symbol tree. **d,** Comparison of pairwise distances within and between centromere clusters in the HOR-symbol tree. **e,** Comparison of αSat lengths among centromere clusters. **f,** Population distributions of centromere clusters. **g,** Comparison of CDR lengths among centromere clusters. **h,** Comparison of CDR positions among centromere clusters. **i,** Differences in flanking sequence similarity among centromere clusters. Boxplots are defined as described in **Methods**.

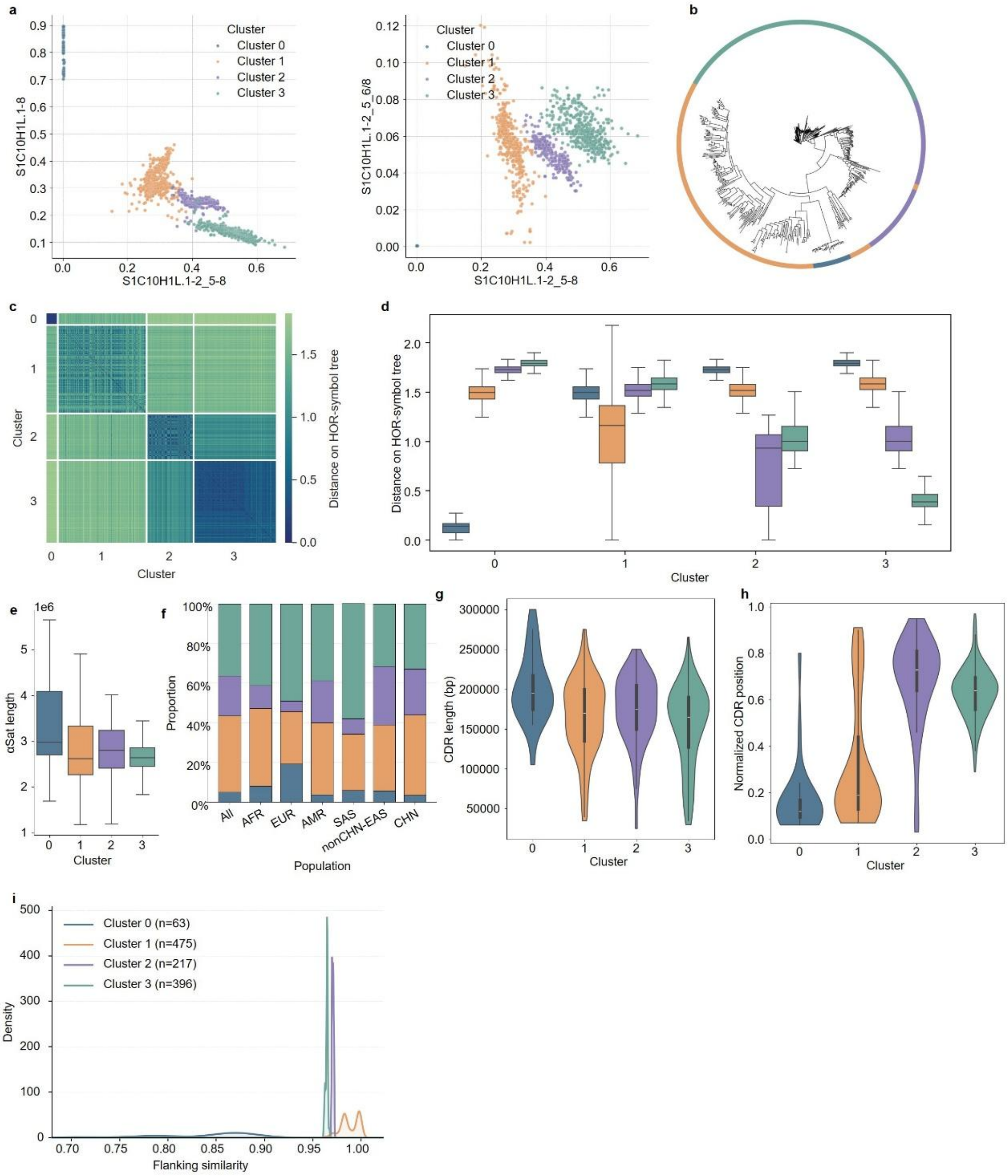


**Supplementary Fig. 10 | Centromere clusters on chromosome 10**. **a,** PHA plots distinguishing the centromere clusters on this chromosome. **b,** HOR-symbol tree constructed on this chromosome. **c,** Heatmap of the pairwise distances calculated from the HOR-symbol tree. **d,** Comparison of pairwise distances within and between centromere clusters in the HOR-symbol tree. **e,** Comparison of αSat lengths among centromere clusters. **f,** Population distributions of centromere clusters. **g,** Comparison of CDR lengths among centromere clusters. **h,** Comparison of CDR positions among centromere clusters. **i,** Differences in flanking sequence similarity among centromere clusters. Boxplots are defined as described in **Methods**.

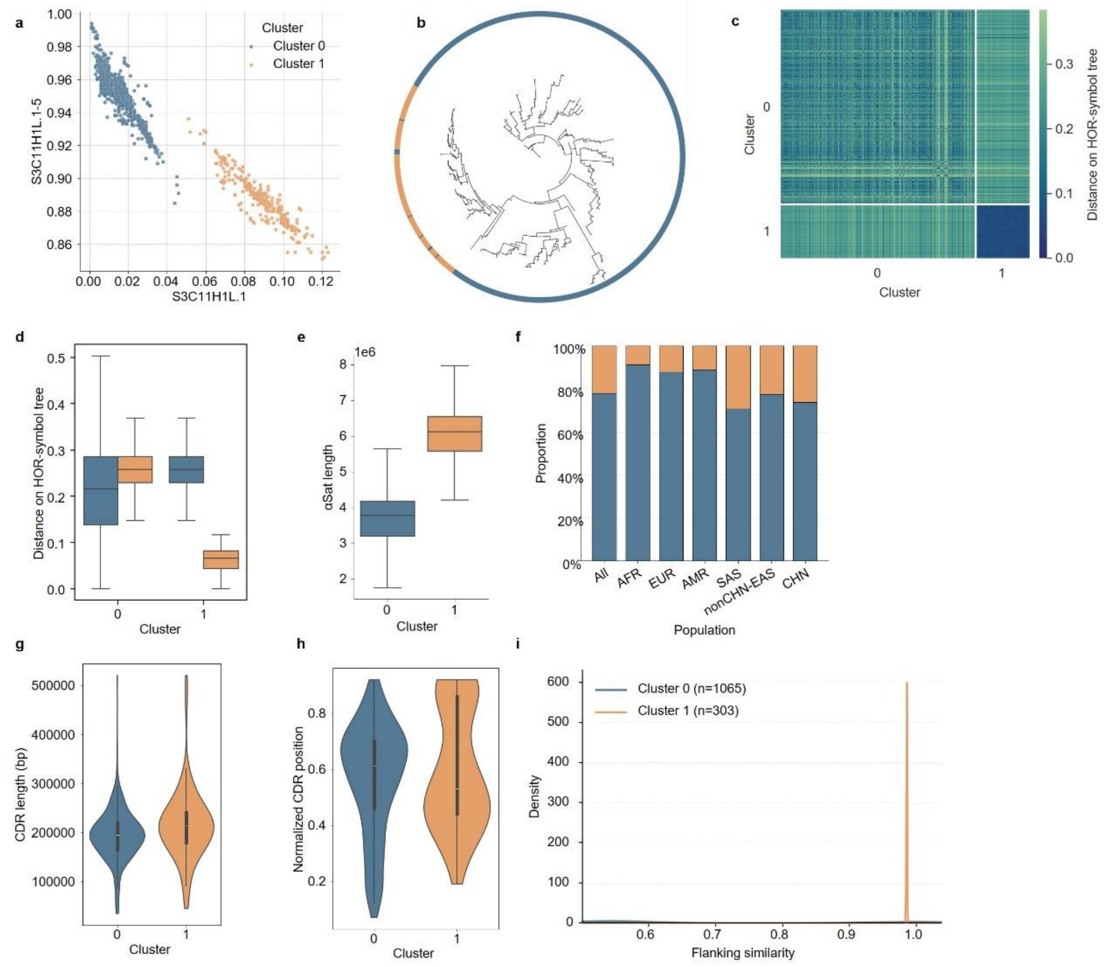



**Supplementary Fig. 11 | Centromere clusters on chromosome 11**. **a,** PHA plots distinguishing the centromere clusters on this chromosome. **b,** HOR-symbol tree constructed on this chromosome. **c,** Heatmap of the pairwise distances calculated from the HOR-symbol tree. **d,** Comparison of pairwise distances within and between centromere clusters in the HOR-symbol tree. **e,** Comparison of αSat lengths among centromere clusters. **f,** Population distributions of centromere clusters. **g,** Comparison of CDR lengths among centromere clusters. **h,** Comparison of CDR positions among centromere clusters. **i,** Differences in flanking sequence similarity among centromere clusters. Boxplots are defined as described in **Methods**.

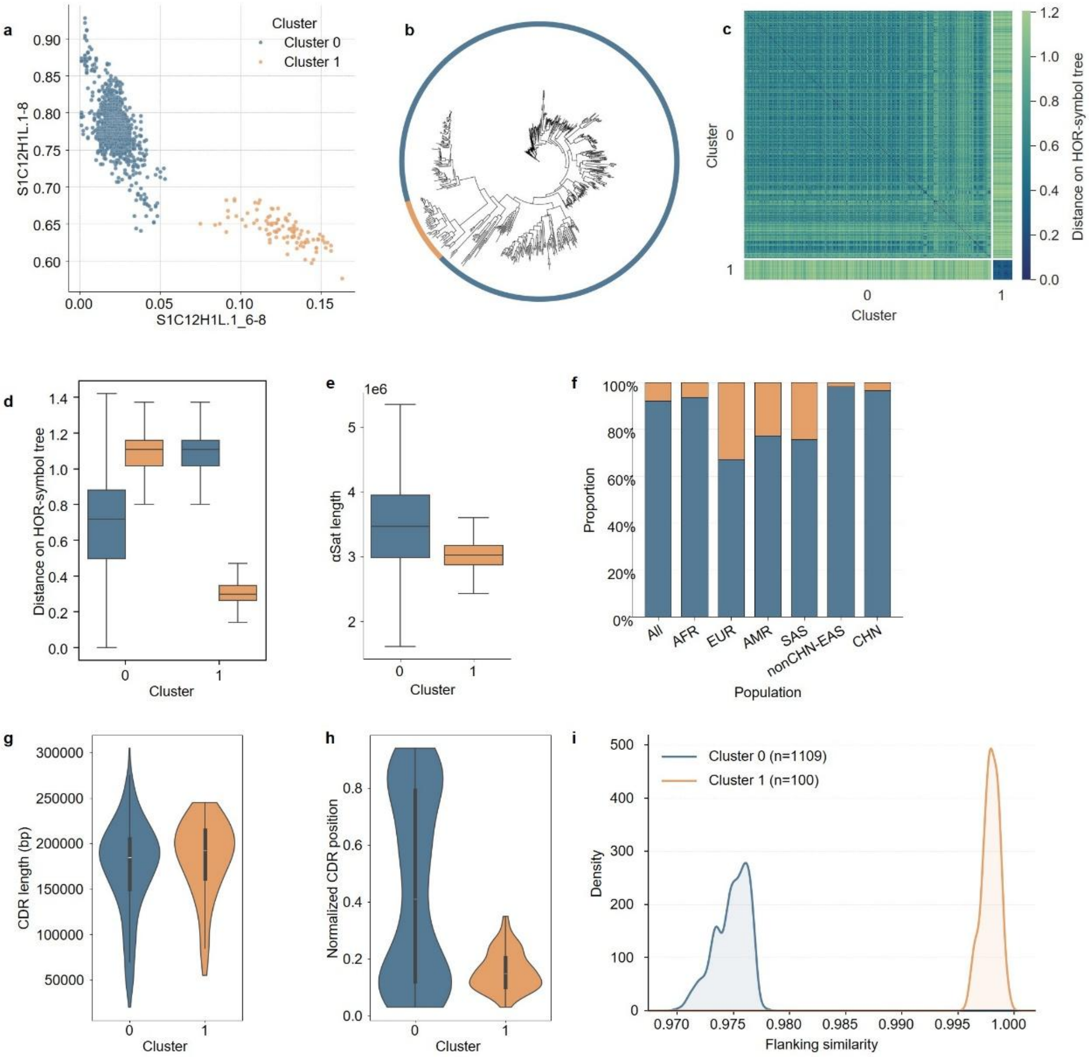


**Supplementary Fig. 12 | Centromere clusters on chromosome 12**. **a,** PHA plots distinguishing the centromere clusters on this chromosome. **b,** HOR-symbol tree constructed on this chromosome. **c,** Heatmap of the pairwise distances calculated from the HOR-symbol tree. **d,** Comparison of pairwise distances within and between centromere clusters in the HOR-symbol tree. **e,** Comparison of αSat lengths among centromere clusters. **f,** Population distributions of centromere clusters. **g,** Comparison of CDR lengths among centromere clusters. **h,** Comparison of CDR positions among centromere clusters. **i,** Differences in flanking sequence similarity among centromere clusters. Boxplots are defined as described in **Methods**.

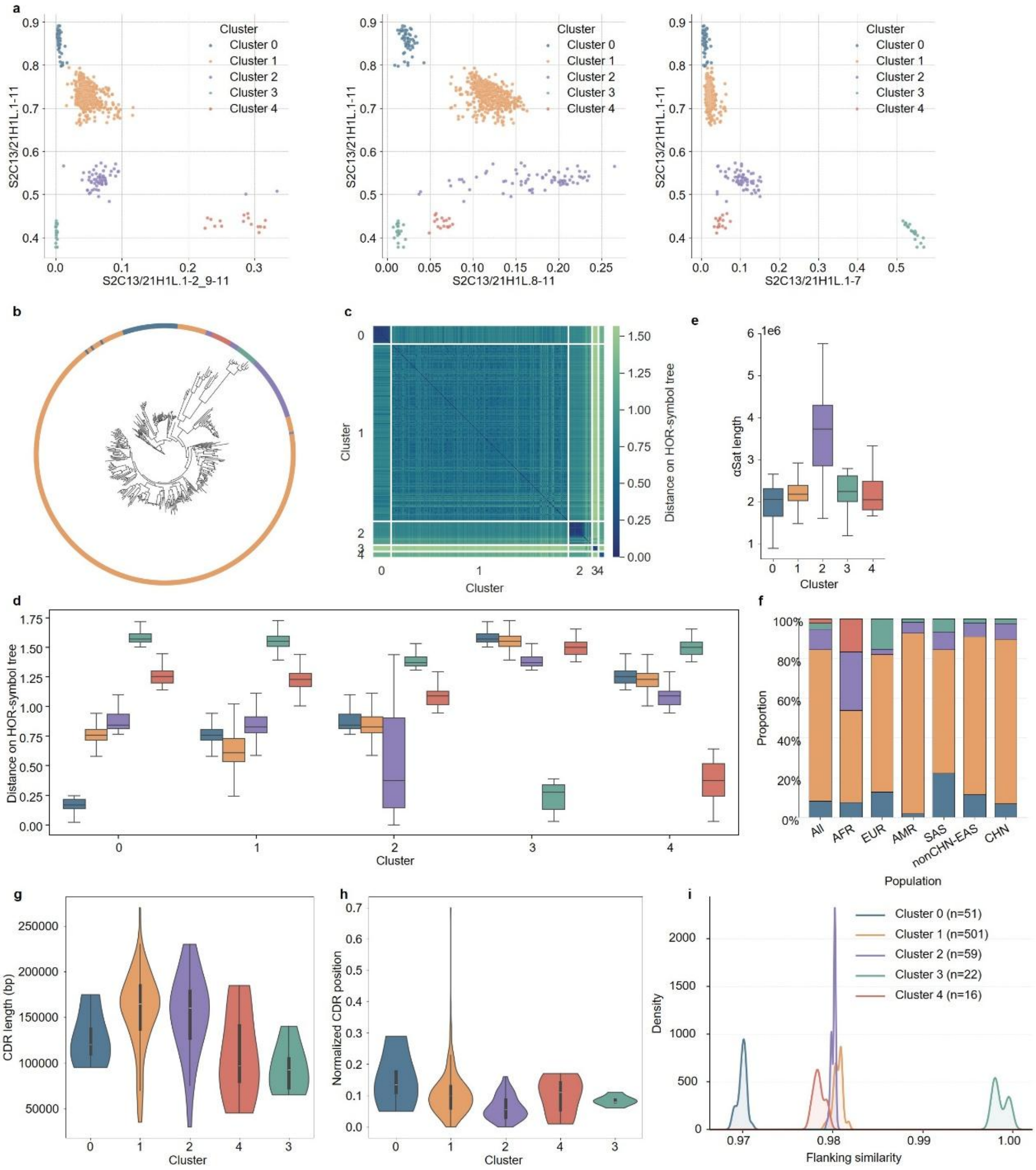


**Supplementary Fig. 13 | Centromere clusters on chromosome 13**. **a,** PHA plots distinguishing the centromere clusters on this chromosome. **b,** HOR-symbol tree constructed on this chromosome. **c,** Heatmap of the pairwise distances calculated from the HOR-symbol tree. **d,** Comparison of pairwise distances within and between centromere clusters in the HOR-symbol tree. **e,** Comparison of αSat lengths among centromere clusters. **f,** Population distributions of centromere clusters. **g,** Comparison of CDR lengths among centromere clusters. **h,** Comparison of CDR positions among centromere clusters. **i,** Differences in flanking sequence similarity among centromere clusters. Boxplots are defined as described in **Methods**.

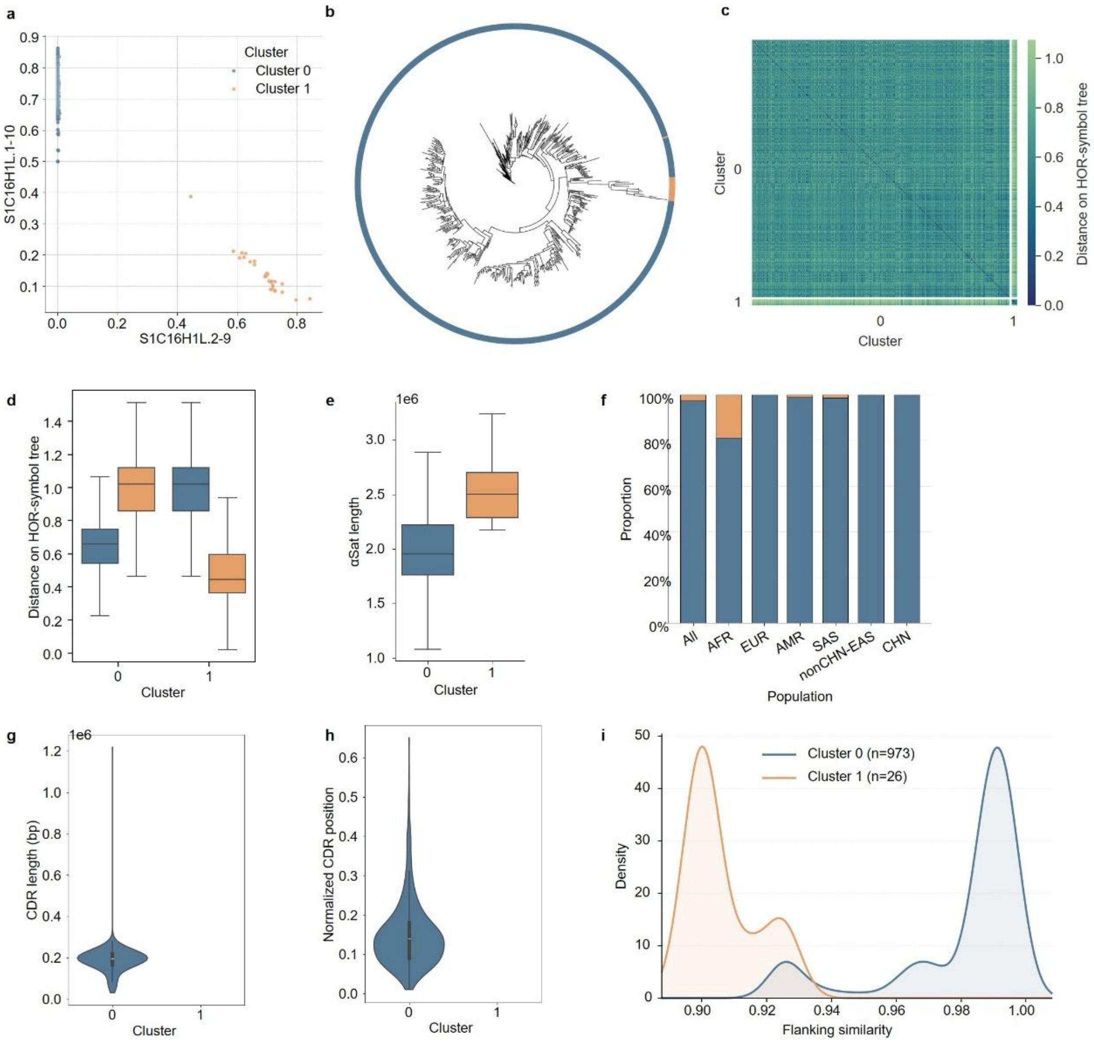


**Supplementary Fig. 14 | Centromere clusters on chromosome 16**. **a,** PHA plots distinguishing the centromere clusters on this chromosome. **b,** HOR-symbol tree constructed on this chromosome. **c,** Heatmap of the pairwise distances calculated from the HOR-symbol tree. **d,** Comparison of pairwise distances within and between centromere clusters in the HOR-symbol tree. **e,** Comparison of αSat lengths among centromere clusters. **f,** Population distributions of centromere clusters. **g,** Comparison of CDR lengths among centromere clusters. **h,** Comparison of CDR positions among centromere clusters. **i,** Differences in flanking sequence similarity among centromere clusters. Boxplots are defined as described in **Methods**.

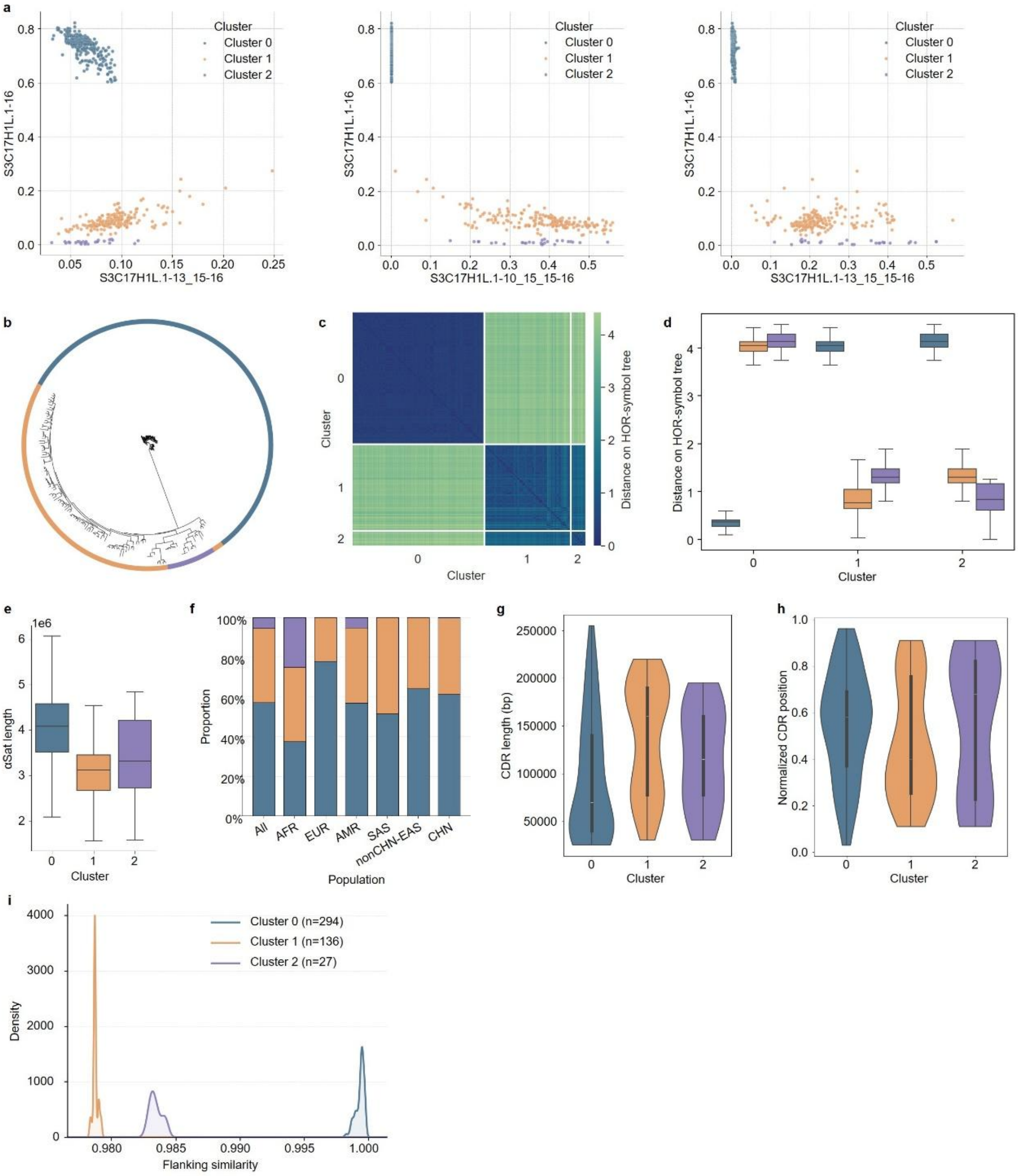


**Supplementary Fig. 15 | Centromere clusters on chromosome 17**. **a,** PHA plots distinguishing the centromere clusters on this chromosome. **b,** HOR-symbol tree constructed on this chromosome. **c,** Heatmap of the pairwise distances calculated from the HOR-symbol tree. **d,** Comparison of pairwise distances within and between centromere clusters in the HOR-symbol tree. **e,** Comparison of αSat lengths among centromere clusters. **f,** Population distributions of centromere clusters. **g,** Comparison of CDR lengths among centromere clusters. **h,** Comparison of CDR positions among centromere clusters. **i,** Differences in flanking sequence similarity among centromere clusters. Boxplots are defined as described in **Methods**.

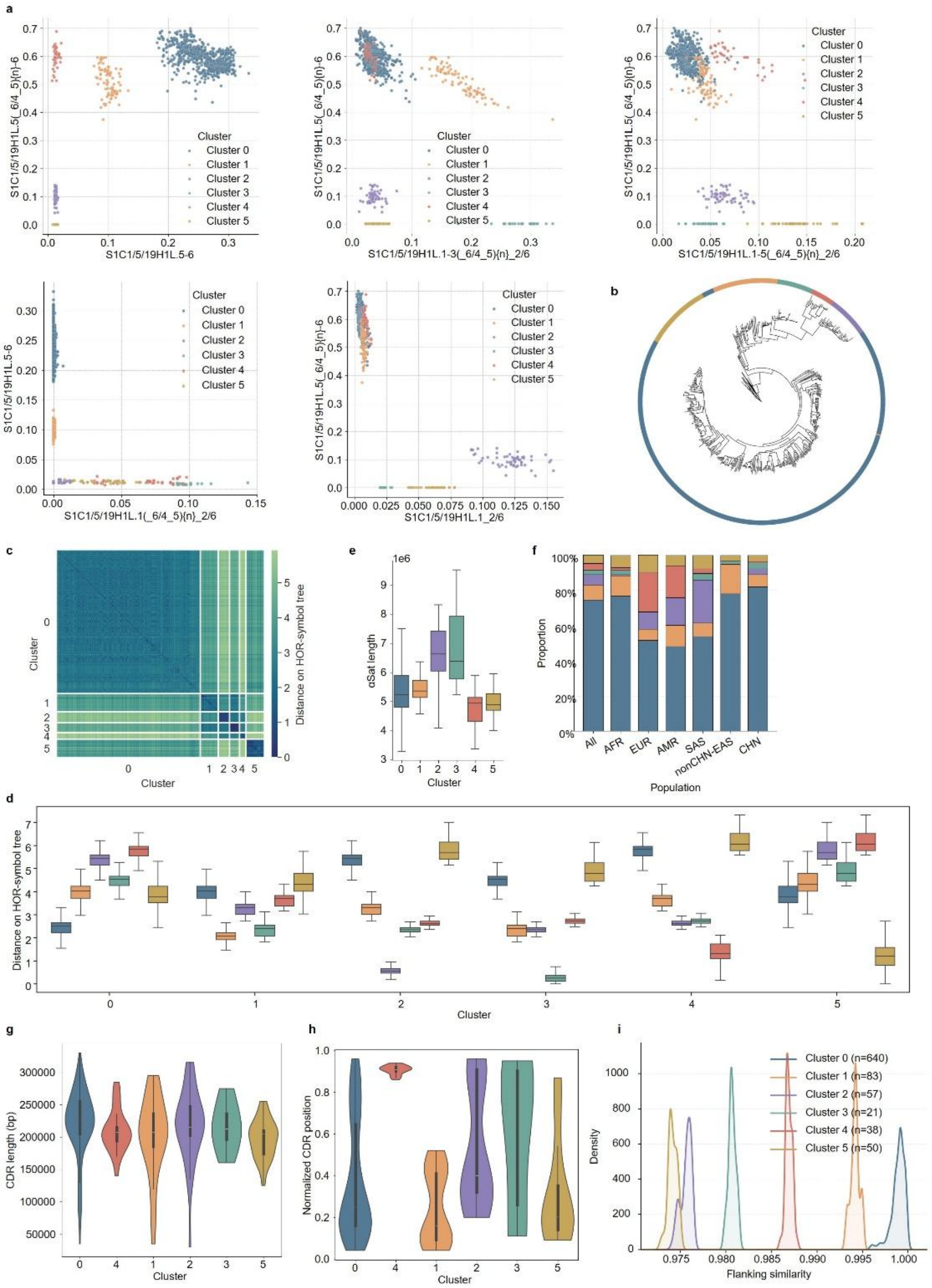


**Supplementary Fig. 16 | Centromere clusters on chromosome 19**. **a,** PHA plots distinguishing the centromere clusters on this chromosome. **b,** HOR-symbol tree constructed on this chromosome. **c,** Heatmap of the pairwise distances calculated from the HOR-symbol tree. **d,** Comparison of pairwise distances within and between centromere clusters in the HOR-symbol tree. **e,** Comparison of αSat lengths among centromere clusters. **f,** Population distributions of centromere clusters. **g,** Comparison of CDR lengths among centromere clusters. **h,** Comparison of CDR positions among centromere clusters. **i,** Differences in flanking sequence similarity among centromere clusters. Boxplots are defined as described in **Methods**.

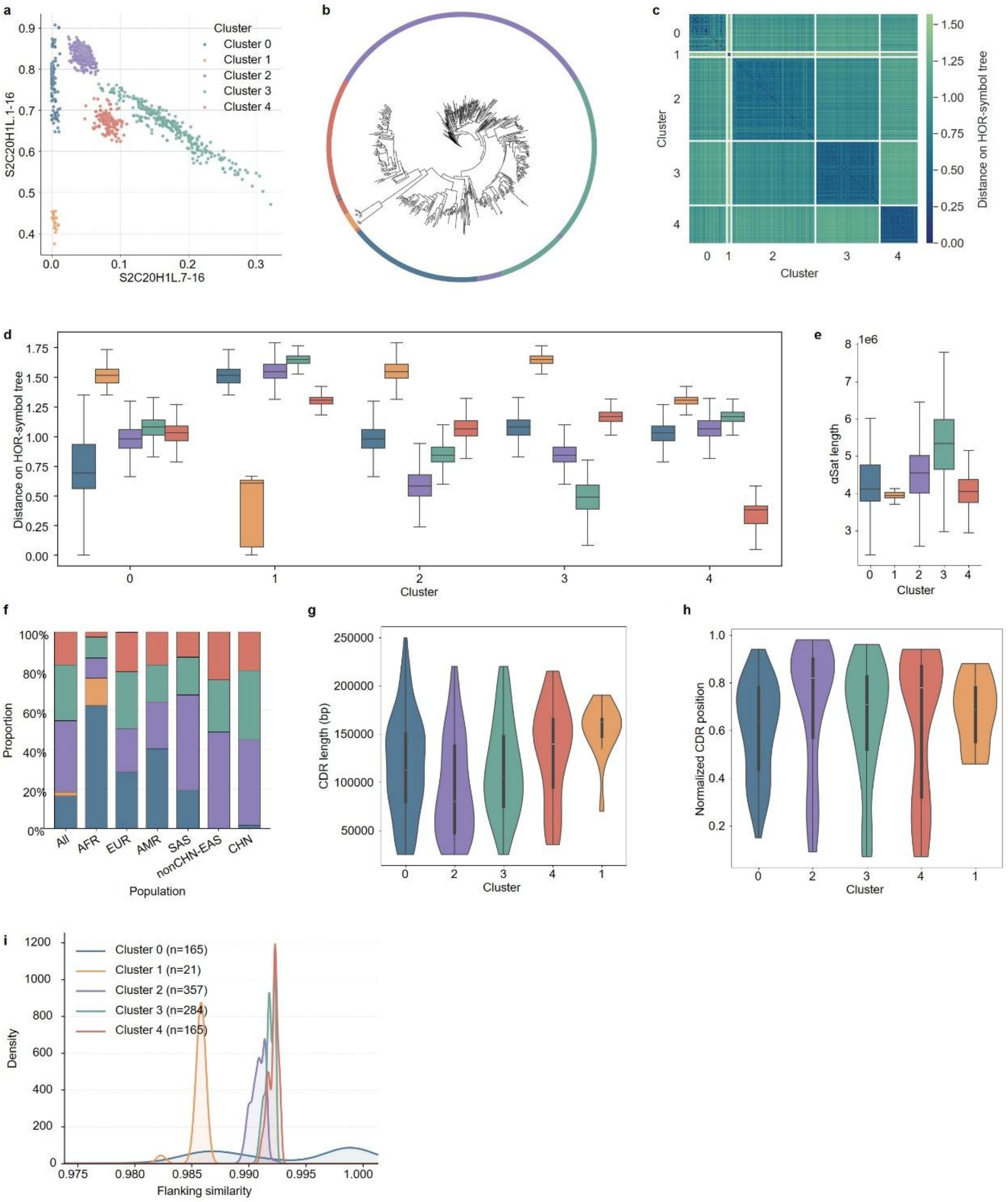


**Supplementary Fig. 17 | Centromere clusters on chromosome 20**. **a,** PHA plots distinguishing the centromere clusters on this chromosome. **b,** HOR-symbol tree constructed on this chromosome. **c,** Heatmap of the pairwise distances calculated from the HOR-symbol tree. **d,** Comparison of pairwise distances within and between centromere clusters in the HOR-symbol tree. **e,** Comparison of αSat lengths among centromere clusters. **f,** Population distributions of centromere clusters. **g,** Comparison of CDR lengths among centromere clusters. **h,** Comparison of CDR positions among centromere clusters. **i,** Differences in flanking sequence similarity among centromere clusters. Boxplots are defined as described in **Methods**.

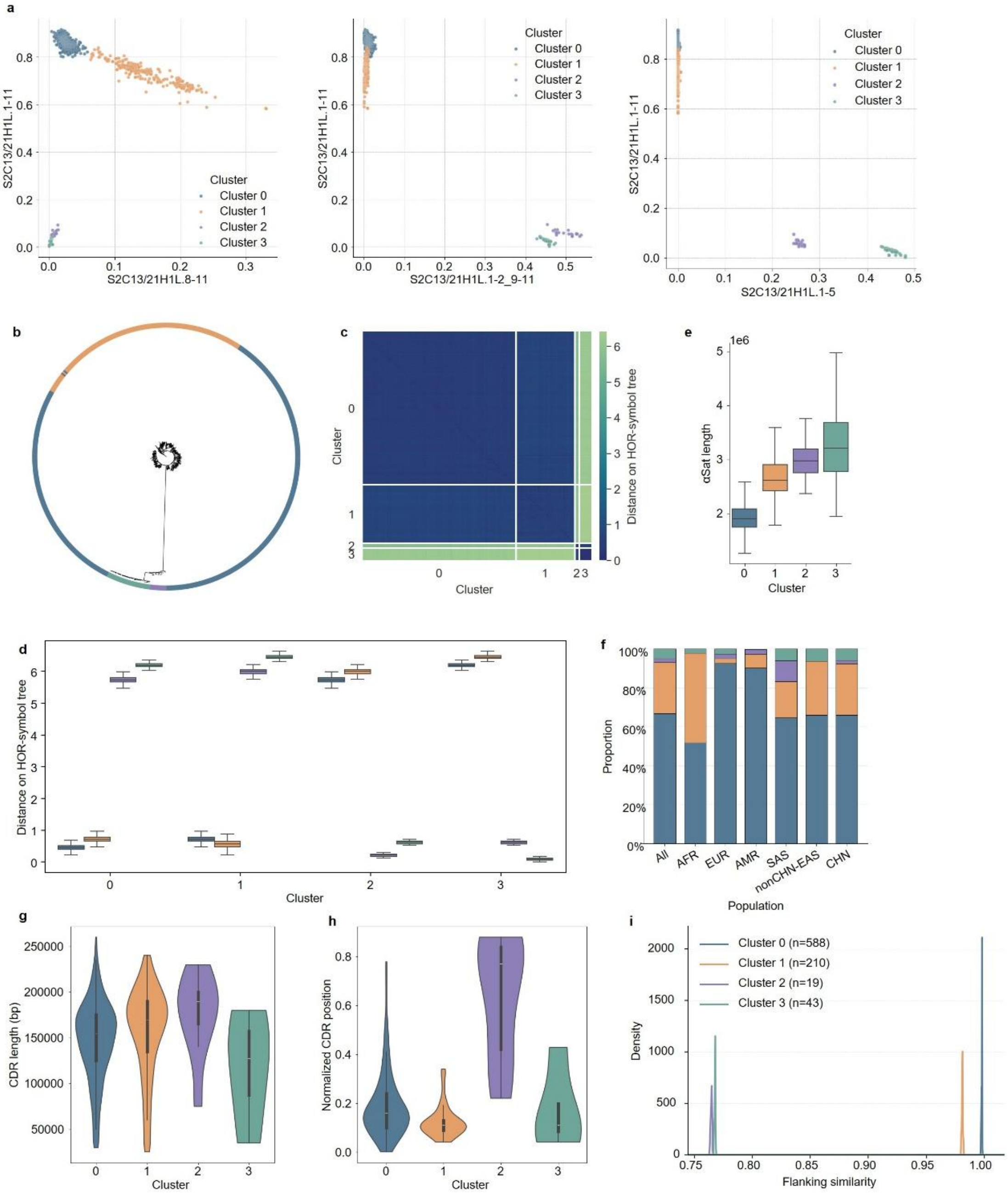


**Supplementary Fig. 18 | Centromere clusters on chromosome 21**. **a,** PHA plots distinguishing the centromere clusters on this chromosome. **b,** HOR-symbol tree constructed on this chromosome. **c,** Heatmap of the pairwise distances calculated from the HOR-symbol tree. **d,** Comparison of pairwise distances within and between centromere clusters in the HOR-symbol tree. **e,** Comparison of αSat lengths among centromere clusters. **f,** Population distributions of centromere clusters. **g,** Comparison of CDR lengths among centromere clusters. **h,** Comparison of CDR positions among centromere clusters. **i,** Differences in flanking sequence similarity among centromere clusters. Boxplots are defined as described in **Methods**.

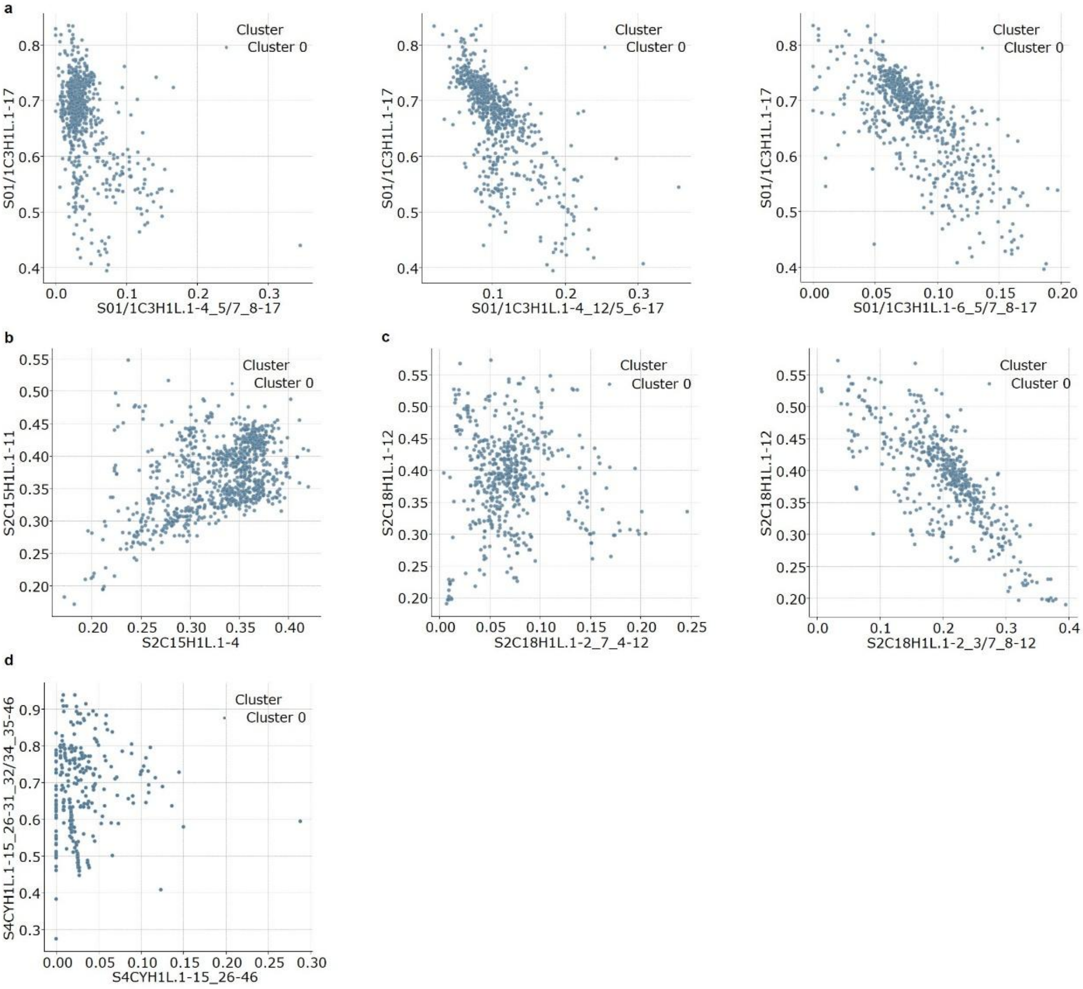


**Supplementary Fig. 19 | PHA plots on chromosome 3, 15, 18 and Y. a-d,** PHA plots on chromosome 3, 15, 18 and Y exhibited no cluster differentiation.
